# Complement-driven chronic inflammation exacerbates progressive cochlear damage and hearing decline following noise injury

**DOI:** 10.64898/2026.12.29.777408

**Authors:** Zixu Guo, Benjamin J Seicol, Mina Shenouda, Angela Wang, Christian Bermel, Katy Garrity, Shengyin Lin, Ruili Xie

## Abstract

Noise insult leads to cochlear tissue damage and immune activation, yet the mechanisms linking these responses to the development of noise-induced hearing loss (NIHL) remain unclear. We investigated the roles of the complement system in the cochlea following noise exposure (NE) in mice. NE induced robust activation of the central complement component C3, recognizing and tracking the dynamic progression of cochlear damage, which persisted in association with uncleared cellular debris for at least two months after injury. Severe NE caused comparable hair cell loss and hearing impairment in both wild-type and C3-knockout (C3KO) mice, but medial olivocochlear terminal damage was mitigated in C3KO. Moderate NE induced similar acute injury in both genotypes, but the subsequent progression of cochlear damage and hearing decline were significantly attenuated in C3KO, accompanied by decreased acute macrophage activation and reduced chronic inflammation. These findings identify complement-driven chronic inflammation as a key mechanism underlying NIHL pathogenesis.

## Introduction

Noise-induced hearing loss (NIHL) is a common sensorineural disorder characterized by cochlear structural damage and functional decline. Depending on the intensity and duration of the noise exposure (NE), it can kill sensory hair cells, disrupt synapses between inner hair cells (IHC) and spiral ganglion neurons (SGN), and damage the efferent medial olivocochlear (MOC) inputs, resulting in NIHL with elevated hearing thresholds and reduced auditory response magnitude.^1–5^ Importantly, cochlear damage can continue to develop after the cessation of acoustic insult, with synaptic and neural degeneration emerging and progressing even after complete recovery of hearing thresholds, leading to accelerated hearing decline over time.^3,6^ Defining the mechanisms that identify NE-induced cochlear damage and govern its resolution over time is therefore critical for understanding the pathogenesis of NIHL.

Immune signaling is increasingly recognized as a key determinant of cochlear responses to acoustic injury. NE induces proinflammatory cytokines, activates resident macrophages, and recruits circulating immune cells to injured cochlear regions.^7–10^ These responses can be beneficial or detrimental. Cochlear macrophages can support neuronal survival and ribbon synapse repair, whereas persistent or excessive macrophage activation can exacerbate hair-cell and synaptic injury.^11–14^ Pharmacological inhibition of proinflammatory pathways including TLR4 and IL-6, attenuates cochlear inflammation and auditory injury after NE.^14–17^ Tissue clearance presents an additional challenge in the organ of Corti, which normally lacks resident professional phagocytes.^18–20^ Supporting cells possess limited phagocytic function and can engulf damaged hair cells and cellular debris, but incompletely cleared remnants may persist long after injury,^1,21,22^ potentially acting as persistent stimuli for chronic inflammation, which was implicated in the pathogenesis of other diseases.^23,24^ The mechanisms that orchestrate NE-induced cochlear damage and the associated immune responses driving the pathogenesis of NIHL remain poorly understood.

The complement system is a core component of the innate immune system and is well positioned to link these processes. It consists of interconnected classical, lectin, and alternative pathways that recognize pathogens and damaged host material, and subsequently trigger multiple effector functions, including inflammation.^25–27^ While the complement system involves a wide array of proteins, C3 is a convergence point for all pathways and a functional mediator of immune responses. Its activation generates the inflammatory mediator C3a and the opsonin C3b,^27–30^ which recruit and activate immune cells to modulate inflammatory responses and facilitate debris clearance.^25,27,30^ The physiological and pathological roles of complement activation have been extensively documented during development and in various diseases.^31–38^ In the auditory system, evidences for complement involvement in normal auditory function and hearing loss are emerging,^39,40^ supported by complement-pathway expression or induction in cochlea transcriptomic studies after noise injury and during aging.^40–43^ However, the mechanisms by which the complement system contributes to cochlear damage following NE and the pathogenesis of NIHL remain to be clarified.

Here, we investigated the spatial and temporal dynamics of C3 activation during noise-induced cochlear pathology and evaluated its functional role in the development of NIHL using mouse models. We found in wild-type mice that C3 deposition marked damaged cochlear structures after NE, revealed their dynamic progression, and persisted in association with uncleared debris for at least 2 months. In contrast, C3KO mice exhibited comparable acute damage but reduced progressive cochlear degeneration and hearing decline, accompanied by decreased acute macrophage activation and attenuated chronic inflammation. These results identify complement C3-dependent signaling as a key mechanism in the recognition and clearance of cochlear damage following NE, and importantly as a driver of chronic cochlear inflammation that promotes progressive cochlear damage and hearing decline during NIHL. Targeting complement signaling may provide a promising strategy to mitigate noise-induced cochlear damage and preserve hearing.

## Results

### Noise exposure (NE) induces damage-associated C3 deposition in the cochlea

To investigate the mechanisms of the complement system in NIHL, we first used CBA/CaJ mice either under control with normal hearing, or after 2 hours of exposure to 8-16 kHz band noise at 112 dB SPL, which is known to induce severe cochlear damage and permanent hearing loss.^2^ Compared to age-matched control, exposed mice at 14 days post-NE (14 DPNE) exhibited significantly elevated ABR thresholds to clicks and tone bursts at 8, 12, 16, and 32 kHz, as well as reduced click-evoked ABR wave I amplitudes (Fig. 1A, B). Histological analyses revealed significant OHC loss in the basal turn (Fig. 1C), whereas IHC numbers remained unchanged across all cochlear turns (Fig. 1D). Synaptic ribbon counts were decreased in the middle and basal turns but remained unchanged in the apical turn (Fig. 1E-G). These pathological changes were consistent with previous reports.^2,44^

**Figure 1.**
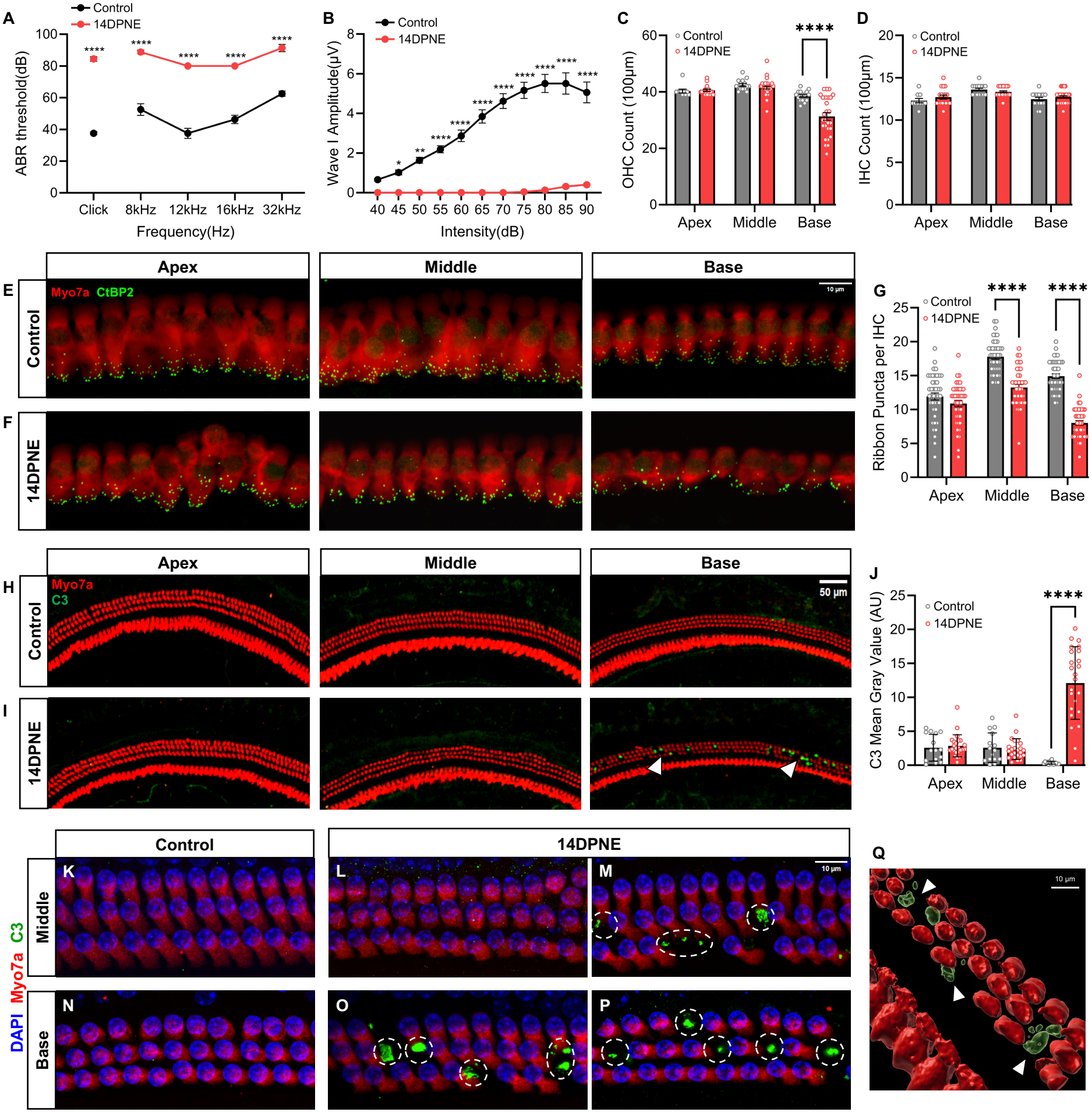
C3 deposition selectively localizes to damaged regions of the organ of Corti following NE. **A:** ABR thresholds in response to clicks and tone bursts in control and NE mice (n = 8 mice/group). **B:** Click-evoked ABR wave I amplitudes in control and NE mice (n = 8 mice/group). **C–D:** OHC and IHC counts in the apical, middle, and basal turns of control and NE cochleae (n ≥ 10 ROIs from 5 control or 8 NE mice/group). **E–F:** Representative images of Myo7a-labeled IHCs (red) and CtBP2-labeled synaptic ribbons (green) in all turns of control and NE cochleae. **G:** Ribbon puncta per IHC across cochlear turns (n = 42 IHCs/group). **H–I:** Representative images of Myo7a-labeled sensory hair cells (red) and C3 immunoreactivity (green) in control and NE cochleae. C3 deposition was concentrated in damaged basal-turn OHC regions (white arrowheads). **J:** Mean C3 fluorescence intensity within OHC regions across cochlear turns (n ≥ 15 ROIs from 5 control or 8 NE mice/group). **K–P:** High-magnification images of DAPI-labeled nuclei (blue), Myo7a-labeled OHCs (red), and C3 immunoreactivity (green) in the middle and basal turns. C3 deposition was absent from intact middle-turn OHC regions after NE (**L**) but occupied gaps left by occasional OHC loss in the middle turn (**M**) and extensive OHC loss in the basal turn (**O–P**; dashed circles). **Q:** 3D reconstruction of the representative image in (**O**), showing Myo7a-labeled sensory hair cells (red) and C3 deposition (green) within OHC gaps. All NE mice were examined at 14DPNE. Statistical comparisons in (**A–D, G, J**) were performed using two-way ANOVA followed by Šídák’s multiple-comparisons test, *P < 0.05; **P < 0.01; and ****P < 0.0001.

To determine whether the complement system is activated in response to NE-induced cochlear damage, we performed immunofluorescence staining for the central complement protein C3. The widely used C3 antibody (#ab11862, Abcam) employed in our experiments recognizes not only intact C3, but also activated C3 cleavage C3b and iC3b, which are major opsonins known to tag pathogens and damaged tissues for immune recognition and clearance.^25,27–30^ As a constitutively expressed soluble protein, C3 immunofluorescence was minimally detected across all cochlear turns in control mice (Fig. 1H), suggesting little or no C3 activation in the auditory sensory epithelium under normal hearing condition. In contrast, NE mice at 14 DPNE showed robust C3 immunofluorescence (Fig. 1I), characterized by a punctate and tissue-associated pattern consistent with activation-associated deposition of C3 fragments.^45,46^ Quantification showed a significant increase of C3 fluorescence intensity in the cochlear basal turn of NE mice (Fig. 1J). Specifically, C3 deposition was absent in regions with structurally intact hair cells (Fig. 1L) but was restricted to areas of missing OHCs (Fig. 1M, O, P). Although the middle turn of NE mice was generally preserved, C3 deposition was observed at occasional sites of OHC loss (Fig. 1M), supporting a damage-associated distribution. Three-dimensional reconstruction confirmed that C3 deposits occupied the spaces formerly occupied by OHCs (Fig. 1Q). Together, these findings demonstrate a close connection between C3 deposition and noise-induced tissue damage, suggesting that the complement system is activated after NE and specifically recognizes damaged tissues of the auditory sensory epithelium.

### C3 deposition tracks the dynamic progression of cochlear damage following NE

NE-induced cochlear damage and subsequent tissue clearance are temporally dynamic processes that underlie the pathogenesis of NIHL.^2,3^ We next examined the temporal dynamics of C3 deposition and its cellular targets following the same 112 dB SPL NE in CBA/CaJ mice. Cochleae were collected at 1 hour (1HPNE), 1 day (1DPNE), 5 days (5DPNE), 14 days (14DPNE), or 60 days (60DPNE) after NE to examine tissues in the cochlear basal turn (Fig. 2), where injury was most severe.

**Figure 2.**
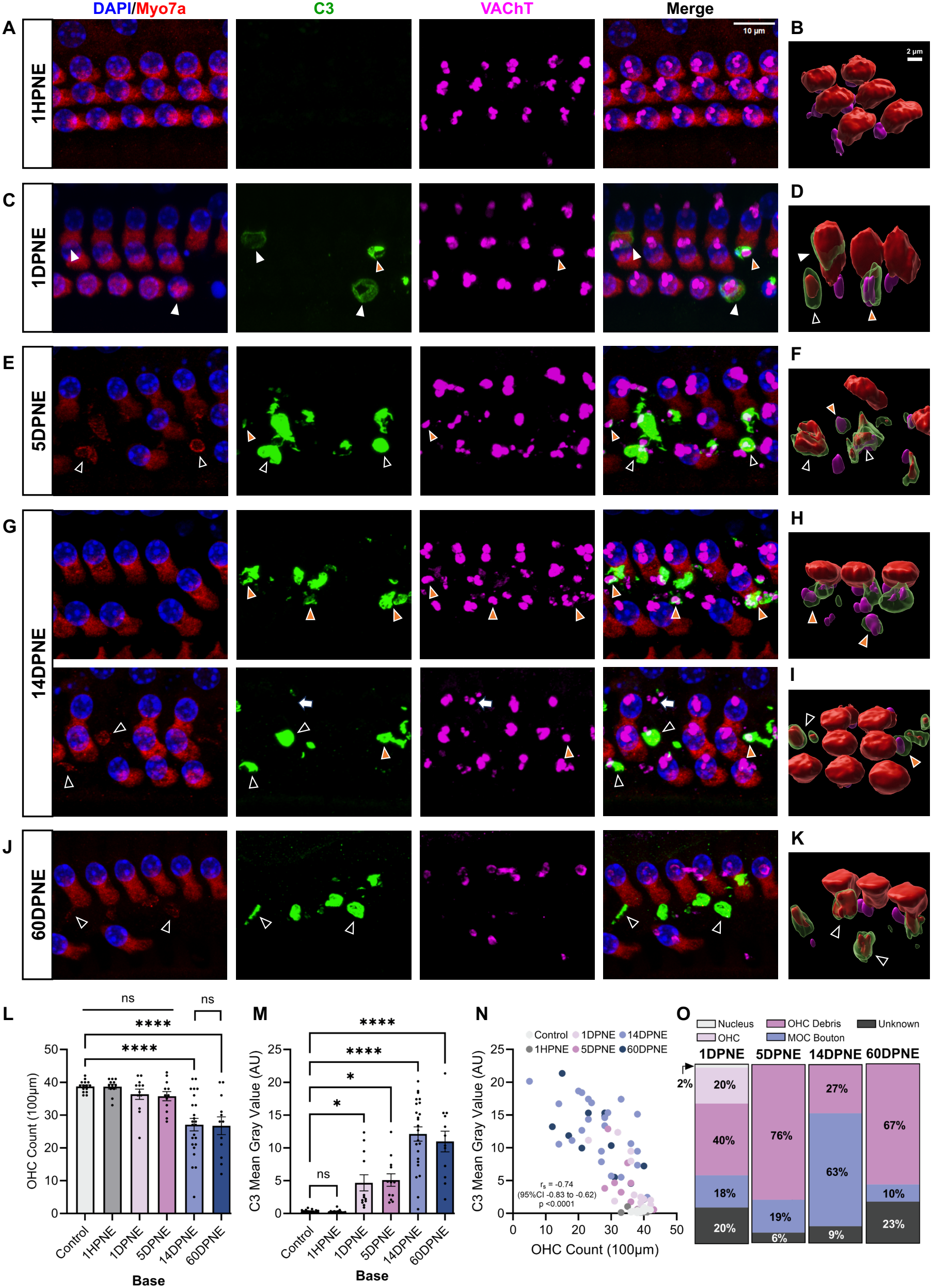
C3 deposition tracks the dynamic progression of cochlear damage following NE. **A:** Representative images from the cochlear basal turn showing DAPI-labeled nuclei (blue), Myo7a-labeled sensory hair cells (red), C3 immunoreactivity (green), and VAChT-labeled MOC boutons (magenta) at 1HPNE. Minimal C3 deposition was detected at this time point. **B:** 3D reconstruction of images in (**A**). **C:** Representative images at 1DPNE. C3 deposition was associated with damaged OHCs (white arrowheads) and occasional orphaned MOC boutons (yellow arrowheads) potentially in early phase of degeneration. **D:** 3D reconstruction of images in (**C**). Black arrowhead marks a small C3-associated Myo7a-positive fragment consistent with OHC debris. **E:** Representative images at 5DPNE. C3 deposition was predominantly associated with Myo7a-positive OHC debris (black arrowheads). **F:** 3D reconstruction of images in (**E**). **G:** Representative images at 14DPNE. C3 deposition was predominantly associated with orphaned MOC boutons (yellow arrowheads), although C3-associated OHC debris (black arrowheads) and occasional C3-negative orphaned boutons (white arrow) were also observed. **H–I:** 3D reconstructions of images in (**G**). **J:** Representative images at 60DPNE, showing persistent C3 deposition associated with uncleared OHC debris (black arrowheads). **K:** 3D reconstruction of images in (**J**). **L:** OHC counts in the basal turns of control and NE cochleae across post-NE time points (n ≥ 12 ROIs from 4–8 mice/group). **M:** Mean C3 fluorescence intensity within basal-turn OHC regions across post-NE time points (n ≥ 12 ROIs from 4–8 mice/group). **N:** Spearman correlation between OHC counts and mean C3 fluorescence intensity across post-NE time points (Spearman *r* = −0.74, P < 0.0001). **O:** Distribution of C3-associated cellular targets across post-NE time points (n = 4–8 mice/group). One-way ANOVA followed by Šídák’s multiple-comparisons test, ns: P > 0.05; *P < 0.05; ****P < 0.0001.

High-magnification imaging and three-dimensional reconstruction revealed the temporal dynamics of C3 deposition and its cellular targets over time (Fig. 2A-K). At 1HPNE, C3 staining in the organ of Corti was minimal, indicating that substantial C3 deposition was not immediately detectable at 1 hour after NE (Fig. 2A, B). At 1DPNE, C3 staining revealed clear deposition that predominantly colocalized with damaged but largely intact OHCs undergoing early degeneration (Fig. 2C, D). We also stained VAChT to identify medial olivocochlear (MOC) efferent boutons, which normally contact the basal pole of OHCs and can persist as orphaned terminals after OHC death.^47,48^ At this stage, we started to observe occasional C3 deposition on orphaned MOC boutons within the regions left by missing OHCs, suggesting that they were tagged for subsequent clearance. Three-dimensional reconstruction also revealed small Myo7a-positive fragments consistent with OHC debris that were not readily apparent in maximum-intensity projections (Fig. 2D). By 5DPNE, C3 deposition was mostly associated with Myo7a-positive OHC debris, consistent with ongoing cellular degeneration (Fig. 2E, F). These Myo7a-positive fragments resembled prestin-positive OHC remnants described in previous studies.^1,49^ At 14DPNE, C3 deposition shifted predominantly to orphaned MOC boutons within gaps left by missing OHCs (Fig. 2G–I, O). Three-dimensional reconstructions showed C3 signal surrounding these orphaned boutons, consistent with their opsonization (Fig. 2H, I). A small subset of orphaned boutons lacked clearly detectable C3 labeling, which might reflect either low levels of C3 deposition at the time of examination or a temporal delay between OHC death and the initiation of MOC degeneration preceding robust C3 deposition (Fig. 2G). C3-associated MOC boutons were occasionally detected at 1DPNE and 5DPNE but represented a relatively small proportion of targets at these earlier time points (Fig. 2C–F, O). C3-associated OHC debris also remained detectable at 14DPNE (Fig. 2G, I). At 60DPNE, C3 deposition remained elevated despite the absence of further significant OHC loss after 14DPNE (Fig. 2J-M). Persistent C3 labeling was primarily associated with residual Myo7a-positive OHC debris similar to that observed at 5DPNE and 14DPNE (Fig. 2J, K, O). Overall, OHC counts progressively declined after NE, reaching a significant loss by 14DPNE and remaining stable through 60DPNE (Fig. 2L). In parallel, C3 fluorescence intensity increased over the same period, peaked at 14DPNE and remained elevated at 60DPNE (Fig. 2M). Although it did not differ significantly from controls at 1HPNE, C3 fluorescence intensity was strongly and inversely correlated with OHC count across post-exposure time points (Fig. 2N).

NE is known to also damage cochlear synapses connecting IHCs and SGNs, which occurs rapidly during exposure.^50^ Despite the reports that complement C3 could activate within minutes after damage in other systems,^51^ we did not observe prominent C3 deposition on cochlear synapses in NE mice, likely due to either the transient nature of the synaptic loss or low-level deposition that was not captured at the selected time points. We developed Calb2-iDTR mice as an alternative injury model to test whether C3 activation is involved in recognizing damaged cochlear synapses and IHCs (Supplementary Fig. 1A). Calb2-iDTR mice express the diphtheria toxin (DT) receptor in calretinin-expressing IHCs and type Ia SGNs.^52^ DT treatment produced extensive IHC loss accompanied by C3 deposition within damaged IHC regions (Supplementary Fig. 1B–E). Particularly, C3 deposition colocalized with damaged IHCs, orphaned CtBP2-positive presynaptic ribbons, orphaned Homer1-positive postsynaptic densities, and residual CtBP2/Homer1 synaptic pairs (Supplementary Fig. 1F–K). Thus, complement activation was not restricted to OHC pathology but was also involved in degenerating pre- and postsynaptic structures in damaged IHC regions.

Together, these results demonstrated that C3 deposition was both damage-dependent and temporally dynamic, closely tracking the progression and severity of NE-induced cochlear damage (Fig. 2O). It initially targeted degenerating OHCs, subsequently localized to OHC debris and orphaned MOC boutons, and remained associated with uncleared debris for at least 60 days after NE. Within the IHC region, C3 activation also recognized damaged IHCs and the pre- and postsynaptic components of the cochlear synapses. It is particularly intriguing that OHC debris persisted long after NE and were continuously recognized by C3 deposition. Because professional phagocytes are normally absent from the organ of Corti and gain only restricted access after NE, debris clearance likely depends largely on nearby supporting cells with limited phagocytic function.^1,19,21,22^ The limited clearance capacity may lead to the persistence of cellular debris in the organ of Corti long after NE, thereby providing a sustained stimulus for prolonged complement activation.

### C3 deposition identifies two distinct forms of MOC terminal degeneration following NE

Previous studies reported that NE-induced cochlear damage involves altered morphology of MOC boutons,^4,53^ but how these terminals degenerate remains unclear. Taking advantage of the damage-specific C3-labeling, we examined the morphology of C3-tagged degenerating MOC boutons at 14DPNE when they were the primary targets of C3-deposition (Fig. 2O). C3-labeled VAChT-positive MOC boutons exhibited morphological heterogeneity that differed substantially from morphologically normal C3-negative boutons (Fig. 3A–G). Based on their VAChT-labeling patterns, C3-labeled boutons were classified into two phenotypes: type 1 boutons appeared compact and shrunken, whereas type 2 boutons appeared enlarged, diffuse, and fragmented (Fig. 3E–G). Type 1 boutons had a significantly smaller VAChT-labeled area than C3-negative boutons but showed comparable mean VAChT fluorescence intensity (Fig. 3H, I), indicating structural shrinkage without a detectable reduction in VAChT signal. In contrast, type 2 boutons had a significantly larger VAChT-labeled area than both C3-negative and type 1 boutons, but drastically reduced mean VAChT fluorescence intensity (Fig. 3H, I), consistent with structural disorganization or loss of VAChT signal. It suggests that MOC boutons likely degenerate through two different pathways following NE, resulting in morphologically distinct patterns, both of which involve the activation of the complement system.

**Figure 3.**
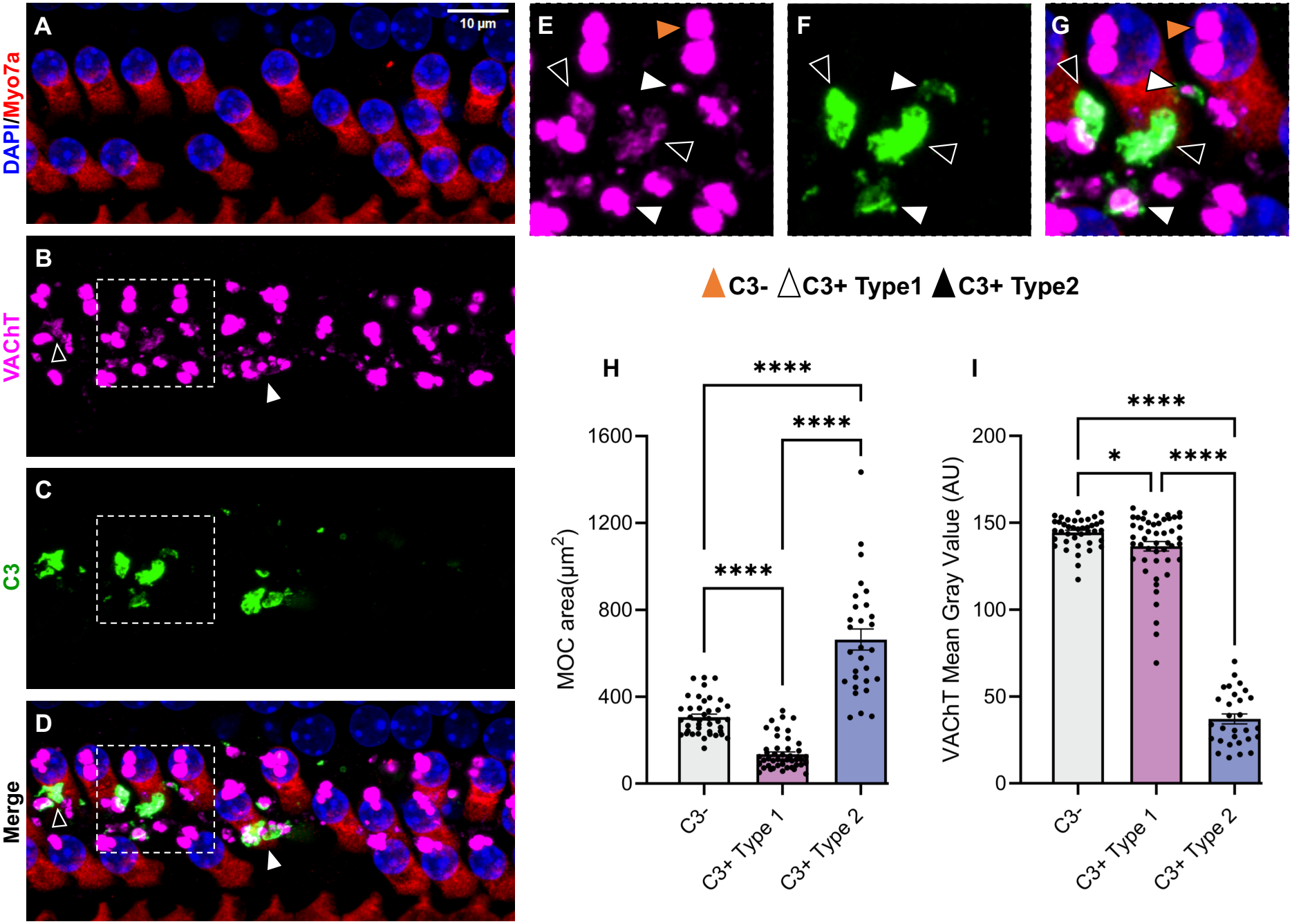
C3 deposition identifies two distinct forms of MOC terminal degeneration following NE. **A–D:** Representative images of DAPI-labeled nuclei (blue), Myo7a-labeled sensory hair cells (red), VAChT-labeled MOC boutons (magenta), and C3 immunoreactivity (green) in NE cochleae. **E–G:** Magnified views of the dashed-ROIs in (**B–D**). C3-positive orphaned MOC boutons exhibited two distinct morphologies: type 1 boutons appeared shrunken (white arrowheads), whereas type 2 boutons appeared enlarged and dispersed (black arrowheads). Both differed from morphologically intact C3-negative boutons (orange arrowheads). **H:** Comparison of bouton area among C3-negative, type 1, and type 2 boutons (n ≥ 29 boutons/category). **I:** Comparison of mean VAChT fluorescence intensity (n ≥ 29 boutons/category). All NE mice were examined at 14DPNE. One-way ANOVA followed by Tukey’s multiple-comparisons test, *P < 0.05; ****P < 0.0001.

### C3 deficiency mitigates MOC efferent bouton degeneration following severe NE

To investigate the functional role of C3 in NIHL, we assessed the hearing and cochlear damages in wild-type (WT) C57BL/6 mice and age-matched homozygous C3KO mice following severe NE. Both mice were exposed to the same 112 dB SPL noise paradigm and compared with non-exposed controls. ABRs were measured at 14DPNE, after which cochleae were collected for histological analysis (Fig. 4A).

**Figure 4.**
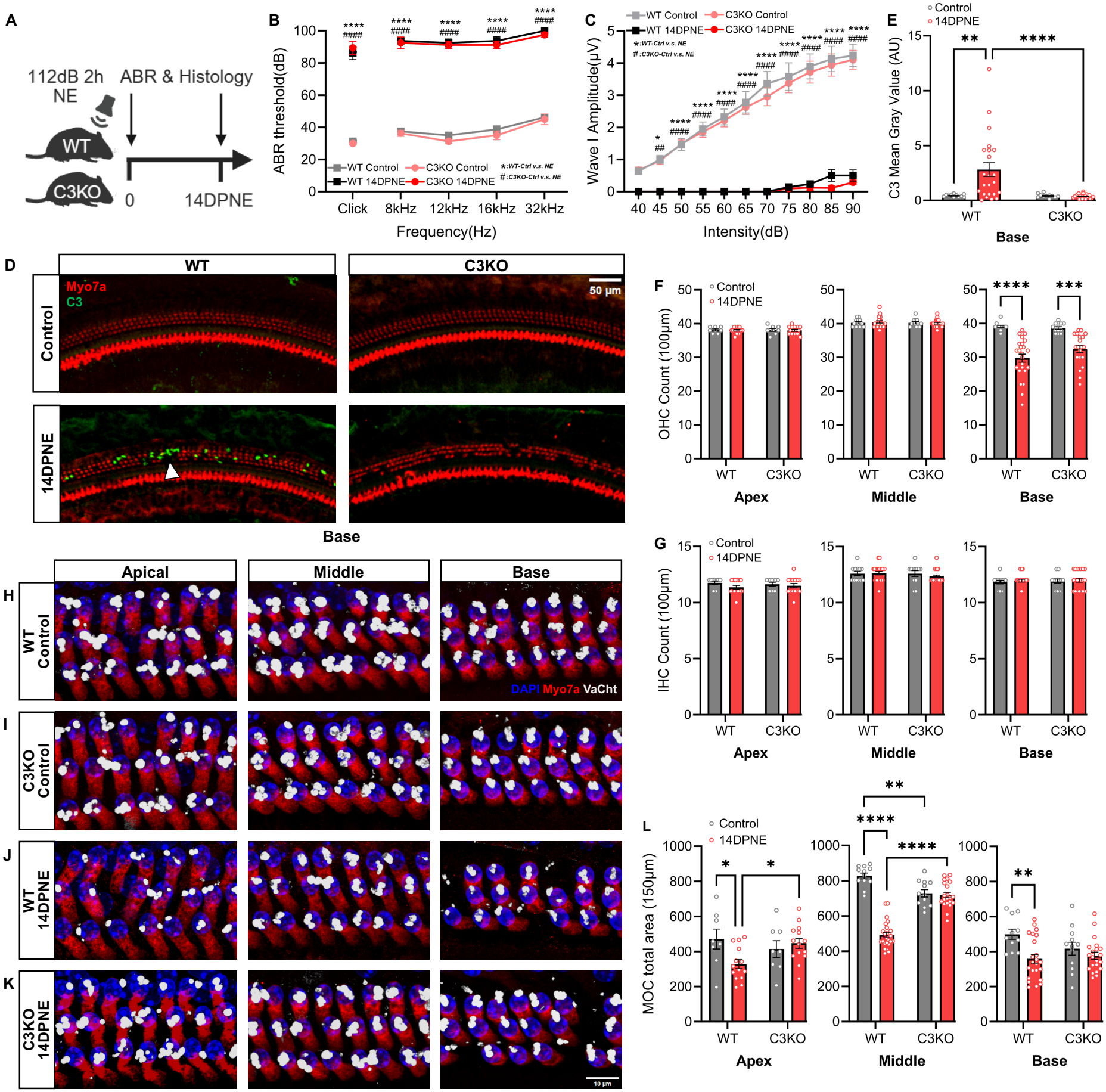
C3 deficiency mitigates MOC efferent bouton degeneration following severe NE. **A**: Experimental design. WT and C3KO mice were exposed to octave-band noise (8–16 kHz) at 112 dB SPL for 2 h. ABRs were measured at baseline and 14DPNE, followed by cochlear collection and histology. **B:** ABR thresholds of WT and C3KO mice under control and after NE (n = 8 mice/group). **C:** ABR click wave I amplitudes (n = 8 mice/group). * Denote comparisons between control and NE WT mice; # denote comparisons between control and NE C3KO mice. **D:** Representative images of Myo7a-labeled sensory hair cells (red) and C3 immunoreactivity (green) in basal turns of WT and C3KO cochleae under control and after NE. C3 deposition was detected in damaged OHC regions of exposed WT mice (white arrowheads) but was absent in exposed C3KO mice. **E:** Mean C3 fluorescence intensity within OHC regions of the cochlear basal turn (n ≥ 11 ROIs from 4–8 mice/group). **F-G:** OHC (**F**) and IHC (**G**) counts in all cochlear turns (n ≥ 8 ROIs from 4–8 mice/group). **H–K:** Representative images of DAPI-labeled nuclei (blue), Myo7a-labeled sensory hair cells (red), and VAChT-labeled MOC efferent boutons (gray) in all cochlear turns of control WT (**H**), control C3KO (**I**), NE WT (**J**), and NE C3KO (**K**) cochleae. **L:** Total VAChT-positive MOC bouton area per 150-µm region in all cochlear turns (n ≥ 8 ROIs from 4–8 mice/group). Two-way ANOVA followed by Šídák’s multiple-comparisons test, */#P < 0.05; **/##P < 0.01; ***P < 0.001; ****/####P < 0.0001.

Under control conditions, C3KO mice exhibited comparable ABR thresholds, wave I amplitudes, hair-cell counts, and ribbon synapse counts to those of WT mice (Fig. 4B, C, F, G; Supplementary Fig. 2B), indicating that C3 deficiency did not substantially disrupt cochlear development or baseline auditory function. Following NE at 14DPNE, both WT and C3KO mice exhibited significantly elevated ABR thresholds, reduced wave I amplitudes, and significant basal-turn OHC loss, whereas IHC counts remained unchanged (Fig. 4B, C, F, G). None of these outcomes differed significantly between noise-exposed WT and C3KO mice. Similar to exposed CBA/CaJ mice (Fig. 1), damage-associated C3 deposition was observed in damaged OHC regions of noise-exposed WT mice but was absent in C3KO mice (Fig. 4D). Mean C3 fluorescence intensity likewise increased after NE in WT mice but remained low in C3KO mice (Fig. 4E), confirming the absence of detectable C3 in their cochleae. Overall, C3 deficiency did not appear to affect the damage of hair cells or hearing function under this severe NE paradigm.

We next examined whether C3 deficiency affected MOC efferent bouton degeneration. Because individual bouton size was highly variable and C3-labeling was absent in C3KO mice to identify damaged MOC boutons, we quantified the total VAChT-labeled bouton area within standardized cochlear segments. Under control conditions, MOC bouton area was comparable between WT and C3KO mice in the apical and basal turns but slightly reduced in C3KO mice in the middle turn (Fig. 4H–L). This isolated baseline difference was not accompanied by abnormalities in auditory function, hair-cell or synaptic ribbon numbers (Fig. 4B, C, F, G; Supplementary Fig. 2B). Following NE at 14DPNE, WT mice showed significant reductions in total MOC bouton area across all cochlear turns (Fig. 4H, J, L). Reductions in the apical and middle turns occurred without detectable OHC loss, indicating that noise-induced MOC changes did not require overt death of the postsynaptic OHC. This finding is consistent with a previous report that NE reduced MOC contacts without causing hair-cell death or permanent threshold elevation.^53^ In contrast, NE did not significantly reduce MOC bouton area in any cochlear turn of C3KO mice (Fig. 4I, K, L). Specifically, exposed C3KO mice retained significantly greater bouton area than noise-exposed WT mice in the apical and middle turns, although the larger area in the basal-turn did not reach significance (Fig. 4L).

Together, these findings suggest that C3 deficiency exerts a protective effect against NE-induced cochlear damage, attenuating the degeneration of MOC boutons in this case, which consists with the notion that complement activation promotes the recognition and clearance of damaged tissue. The lack of protection in C3KO mice with respect to hair cell survival or hearing function may reflect a ceiling effect resulting from the severe cochlear damage induced by the 112 dB SPL NE.

### C3 deficiency attenuates progressive cochlear damage and hearing decline following moderate NE

We further tested the effects of C3 deficiency under a moderate NE paradigm using octave-band noise (8–16 kHz) at 106 dB SPL for 2 hours. ABR and cochlear pathology were evaluated at 14DPNE and 60DPNE (Fig. 5A), when hearing thresholds had largely stabilized following the rapid post-exposure changes.^2,3^

**Figure 5.**
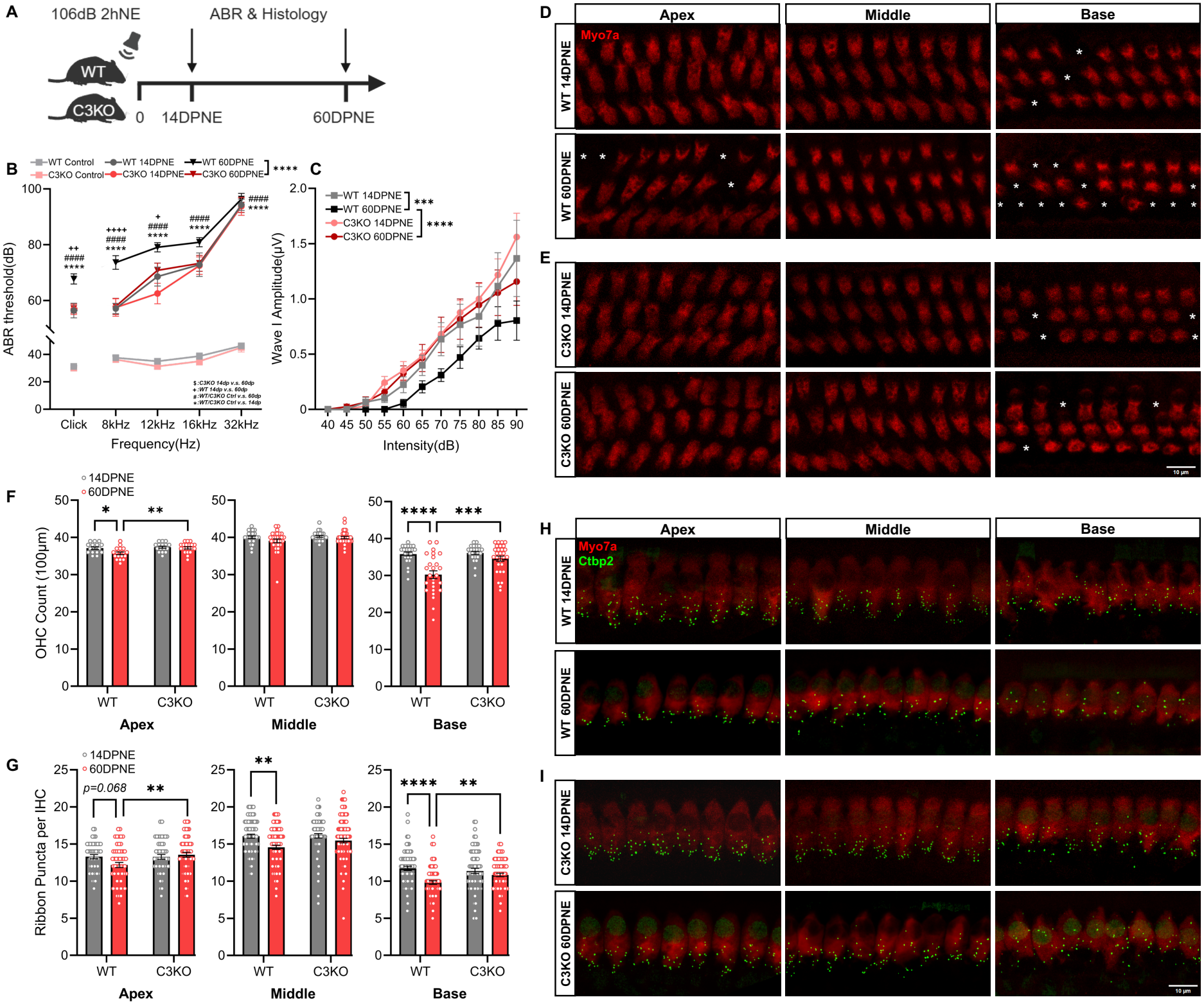
C3 deficiency attenuates progressive cochlear damage and hearing decline following moderate NE. **A:** Experimental design in moderate NE paradigm. ABRs were evaluated at either 14DPNE or 60DPNE, followed by histological analysis. **B:** ABR thresholds in WT and C3KO mice under control or after NE at 14DPNE and 60DPNE (n = 8–12 mice/group). * denote comparisons between controls and the corresponding 14DPNE groups; # denote comparisons between controls and the corresponding 60DPNE groups; + signs denote comparisons between day 14 and day 60 WT mice; and $ denote comparisons between day 14 and day 60 C3KO mice. **C:** ABR click wave I amplitudes in NE WT and C3KO mice at 14DPNE and 60DPNE (n = 8–12 mice/group). **D-E:** Representative images of Myo7a-labeled OHCs (red) in all cochlear turns of NE WT (**D**) and C3KO (**E**) mice at 14DPNE and 60DPNE. Asterisks indicate missing OHCs. **F:** OHC counts per 100-µm region in all turns of NE WT and C3KO cochleae at 14DPNE and 60DPNE (n ≥ 16 ROIs from 8–12 mice/group). **G:** Number of CtBP2-positive ribbon puncta per IHC in all turns of NE WT and C3KO cochleae at 14DPNE and 60DPNE (n ≥ 48 IHCs/group). **H-I:** Representative images of Myo7a-labeled IHCs (red) and CtBP2-labeled synaptic ribbons (green) in all cochlear turns of NE WT (**H**) and C3KO (**I**) mice at 14DPNE and 60DPNE. Two-way ANOVA followed by Šídák’s multiple-comparisons test, */+P < 0.05; **/++P < 0.01; ***P < 0.001; ****/####/++++P < 0.0001.

Both genotypes exhibited elevated ABR thresholds and reduced click-evoked wave I amplitudes (Fig. 5B-C). At 14DPNE, these measures were comparable between WT and C3KO mice, indicating that C3 deficiency did not substantially alter the initial functional consequences of moderate NE. Between 14DPNE and 60DPNE, however, WT mice exhibited further threshold elevations, particularly in response to clicks and tone bursts at 8 and 12 kHz, together with an additional reduction in wave I amplitude (Fig. 5B-C). In contrast, auditory function remained comparatively stable in C3KO mice over the same interval. Consequently, at 60DPNE, C3KO mice had significantly lower ABR threshold and higher wave I amplitude than WT mice (Fig. 5B-C). These findings indicate that C3 deficiency does not prevent the initial noise-induced hearing impairment but limits its subsequent progression.

Histological findings were consistent with the functional outcomes. At 14DPNE, OHC and synaptic ribbon counts were comparable between noise-exposed WT and C3KO mice across cochlear turns (Fig. 5D-I). Between 14DPNE and 60DPNE, WT mice exhibited additional OHC loss in the apical and basal turns, whereas OHC counts remained stable across all turns in C3KO mice (Fig. 5D-F). At 60DPNE, C3KO mice retained more OHCs than WT mice in the apical and basal turns. Ribbon synapse counts also declined between 14DPNE and 60DPNE in the middle and basal turns of WT mice, with a nonsignificant trend in the apical turn (Fig. 5G-I). Remarkably, no such decrease was observed in any cochlear turn in exposed C3KO mice. Overall, C3KO mice retained significantly more ribbon synapses than WT mice in the apical and basal turns at 60DPNE.

Together, these results showed that C3 deficiency indeed helps attenuate cochlear damage and preserve hearing after moderate NE. It had little detectable effect on cochlear injury or hearing at 14DPNE, but prevented subsequent deterioration of ABR thresholds, wave I amplitudes, OHCs and ribbon synapses through 60DPNE. These findings suggest that complement activation following NE (Fig. 2) contributes to the progressive cochlear degeneration and development of NIHL.

### C3 deficiency reduces acute macrophage activation and attenuates chronic inflammation following NE

One major effector function of complement activation is to initiate immune responses,^25–27^ whose persistence can increase susceptibility to subsequent injury or directly contribute to tissue damage.^23,24,54,55^ The persistence of C3 deposition and OHC debris in the cochlea through 60DPNE, together with the observed protection against subsequent degeneration in C3KO mice, suggest that sustained C3 activation following NE may serve as a persistent stimulus for cochlear inflammation, thereby exacerbating progressive cochlear damage. To test this hypothesis, we studied the immune responses in WT and C3KO mice following NE at 106 dB SPL. Macrophages were examined using Iba-1 staining at 5DPNE and 60DPNE to assess acute and chronic inflammation, and compared with non-exposed controls. CD68 fluorescence within these cells were quantified as an index of lysosomal and phagocytic activity to reflect macrophage activation level.^39,55,56^

Under control conditions, macrophage abundance was comparable between WT and C3KO cochleae across all turns and regions, with minimal CD68 immunoreactivity observed (Fig. 6A– D; Supplementary Figs. 3-4), indicating that C3 deficiency did not alter baseline macrophage homeostasis. At 5DPNE, both genotypes showed elevated macrophage abundance and CD68 immunoreactivity relative to controls throughout the basilar membrane (BM) and OSL (Supplementary Figs. 3-5). Macrophage counts did not differ between WT and C3KO mice in any region (Fig. 6E–G; Supplementary Fig. 5). However, CD68 immunoreactivity was significantly lower in C3KO macrophages in the apical and middle BM and throughout the OSL, while the difference was not statistically significant in the basal BM (Fig. 6E, F, H; Supplementary Fig. 5). Thus, C3 deficiency attenuated early macrophage activation without preventing macrophage accumulation. Despite this reduced acute immune response, C3KO mice exhibited auditory and cochlear injury comparable to that observed in WT mice at 14DPNE (Fig. 5), indicating that attenuation of the early macrophage response was insufficient to alter established injury at this time point. At 60DPNE, WT cochleae retained significantly elevated macrophage numbers throughout the BM and in the basal OSL relative to controls (Supplementary Fig. 3A, C). CD68 immunoreactivity also remained elevated across all turns of both the BM and OSL (Supplementary Fig. 3B, D), demonstrating sustained macrophage activation, consistent with previous reports.^54,55^ In striking contrast, macrophage abundance in C3KO cochleae returned to baseline levels in the middle and basal BM and throughout the OSL, remaining unchanged only in the apical BM. CD68 immunoreactivity also returned to baseline in the middle and basal BM and in the apical OSL. (Supplementary Fig. 3A–D). Comparing between two genotypes, macrophage numbers in C3KO mice at 60DPNE were significantly lower in the basal BM and middle and basal OSL than those of WT mice, with no differences observed in the apical or middle BM or apical OSL (Fig. 6I–K; Supplementary Fig. 6). CD68 immunoreactivity was also drastically lower in C3KO macrophages in the apical and middle BM and across all OSL turns, but did not differ in the basal BM (Fig. 6I, J, L; Supplementary Fig. 6). Thus, persistent C3 activation in WT mice promoted both macrophage accumulation and activation during the chronic phase, which were attenuated by C3 deficiency in C3KO mice.

**Figure 6.**
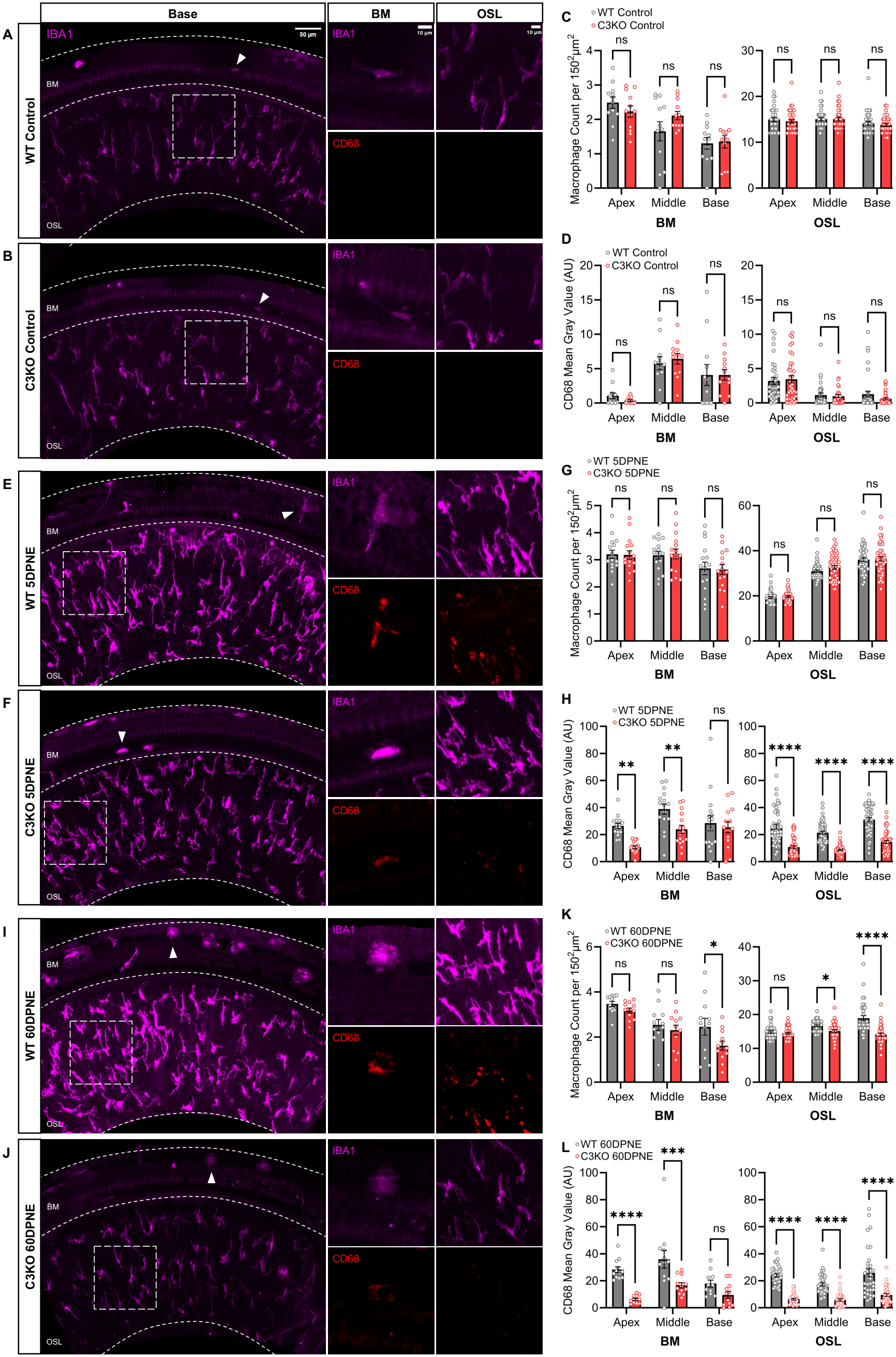
C3 deficiency reduces acute macrophage activation and attenuates chronic inflammation following NE. **A-B:** Representative images of Iba1-labeled cochlear macrophages (magenta) and CD68 immunoreactivity (red) in the BM and OSL of basal turns from control WT (**A**) and C3KO (**B**) cochleae. **C:** Macrophage counts in the BM and OSL of all cochlear turns, normalized to a 22,500-µm² sampling area (150 × 150 µm; n ≥ 12 ROIs from 6 cochleae/group). **D:** Mean CD68 fluorescence intensity within Iba1-positive macrophages in the BM and OSL of cochlear turns (n ≥ 12 ROIs from 6 cochleae/group). **E-F:** Representative images of macrophages and CD68 immunoreactivity in the basal-turn BM and OSL of NE WT (**E**) and C3KO (**F**) cochleae at 5DPNE. **G:** Macrophage counts in the BM and OSL of all cochlear turns at 5DPNE, normalized to a 22,500-µm² sampling area (n ≥ 16 ROIs from 8 cochleae/group). **H:** Mean CD68 fluorescence intensity within Iba1-positive macrophages in the BM and OSL of all cochlear turns at 5DPNE (n ≥ 16 ROIs from 8 cochleae/group). **I-J:** Representative images of macrophages and CD68 immunoreactivity in the basal-turn BM and OSL of NE WT (**I**) and C3KO (**J**) cochleae at 60DPNE. **K:** Macrophage counts in the BM and OSL of all cochlear turns at 60DPNE, normalized to a 22,500-µm² sampling area (n ≥ 12 ROIs from 6 cochleae/group). **L:** Mean CD68 fluorescence intensity within Iba1-positive macrophages in the BM and OSL at 60DPNE (n ≥ 12 ROIs from 6 cochleae/group). In **A, B, E, F, I,** and **J**, the four right panels show magnified views of the macrophages indicated by white arrowheads or dashed boxes in left panels. Two-way ANOVA followed by Šídák’s multiple-comparisons test, ns, P > 0.05; *P < 0.05; **P < 0.01; ***P < 0.001; and ****P < 0.0001.

These results showed that, while C3 was not required for baseline macrophage homeostasis and early macrophage accumulation following NE, it played a critical role in promoting full macrophage activation at 5DPNE and maintaining macrophage accumulation and activation through 60DPNE. Such elevated macrophage responses were largely attenuated in the cochleae of exposed C3KO mice, coinciding with mitigated OHC loss, ribbon-synapse degeneration, and progressive hearing loss between 14DPNE and 60DPNE. In summary, this study identifies the complement system as a novel mechanism contributing to NIHL pathogenesis, in which NE-induced cochlear damage triggers complement activation, promoting acute macrophage responses and sustaining chronic cochlear inflammation, thereby driving progressive cochlear damage and contributing to the development of NIHL (Fig. 7). Disruption of complement activation, achieved through C3 deficiency in this study, attenuates NE-induced chronic inflammation and mitigates NE-induced cochlear damage, thereby preserving hearing function.

**Figure 7.**
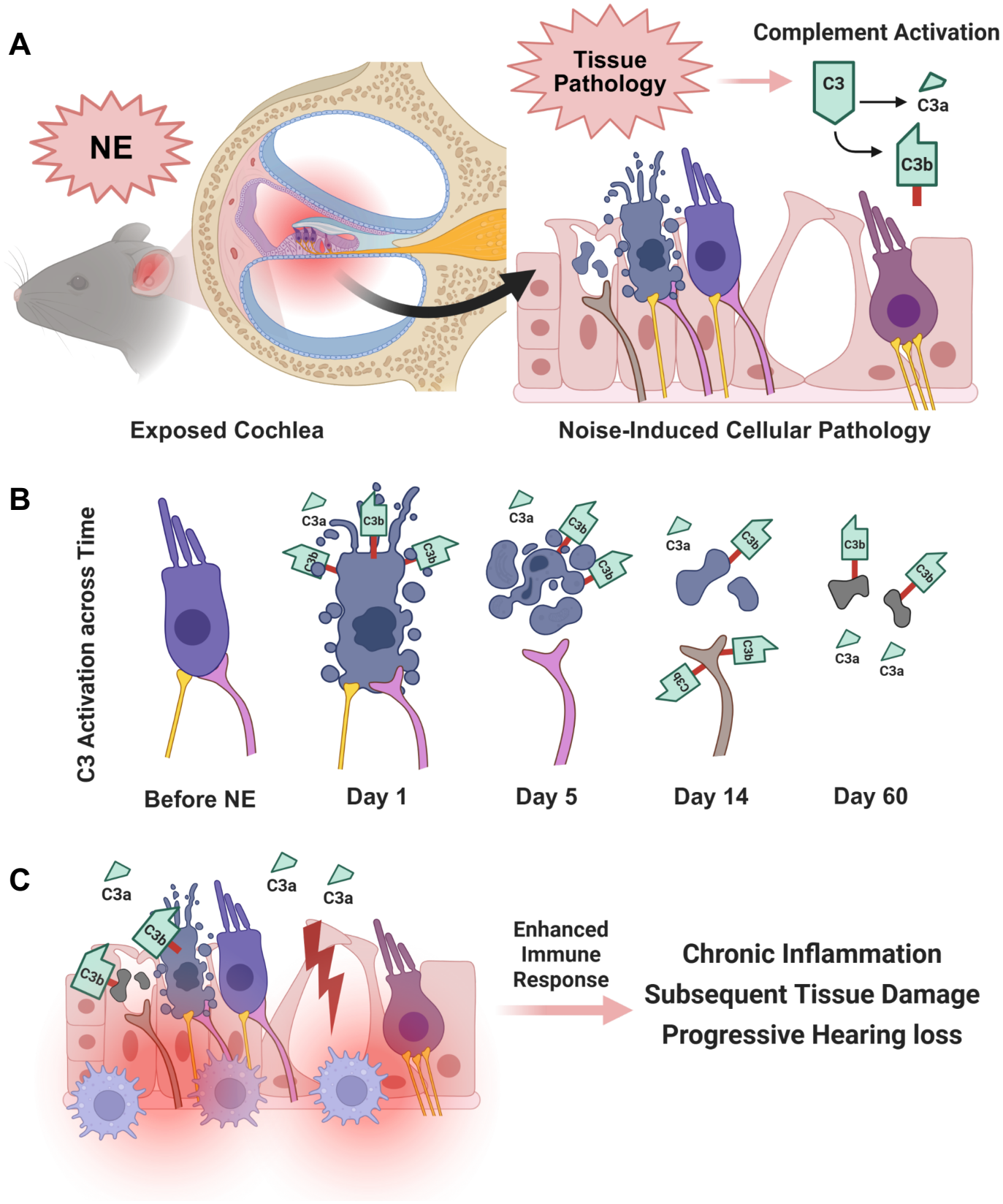
Working model of complement activation in NIHL pathogenesis. **A:** NE induces cellular injury in the organ of Corti, triggering complement activation. C3 cleavage generates C3a, which promotes inflammatory signaling, and C3b/iC3b, which deposit on damaged cellular structures and facilitate their recognition and clearance. **B:** C3 deposition dynamically tracks the progression of cochlear pathology. C3 deposition is minimal before NE, localizes to degenerating OHCs at 1DPNE, shifts predominantly to OHC debris at 5DPNE, and targets orphaned MOC efferent boutons and residual OHC debris at 14DPNE. At 60DPNE, C3 remains associated with uncleared OHC debris, indicating incomplete injury resolution and prolonged complement activation. **C:** Persistent C3 deposition and complement-mediated inflammatory signaling drive sustained cochlear macrophage accumulation and activation, thereby promoting chronic inflammation, secondary tissue degeneration, and progressive hearing loss. All illustrations are created using BioRender.

## Discussion

The development of NIHL begins with NE induced acute cochlear tissue damage and immediate hearing loss, followed by a rapid phase of structural and functional recovery over the subsequent 1-2 weeks, before transitioning to a chronic phase of progressive cochlear degeneration and hearing decline that often outpace those observed during normal aging.^2,6,54^ The process involves complex cochlear immune responses that help identify, repair, or clear damaged tissue. The mechanisms coordinating these responses to drive NIHL progression were unclear, particularly during the chronic phase. Here, we show for the first time that the complement system is activated following noise injury, selectively recognizing damaged tissue and dynamically tracking cochlear damage throughout the course of NIHL. Functionally, complement activation promotes acute immune response following NE but does not appear to influence the immediate extent of tissue damage or hearing loss. Rather, persistent complement activation in the cochlea, sustained by uncleared cellular debris, drives chronic inflammation that exacerbates progressive cochlear degeneration and accelerates long-term hearing decline. Our findings establish complement activation as a key driver of NIHL pathogenesis, underlying the accelerated hearing loss following acoustic insult.

The contribution of complement activation in NIHL overlaps with other injury-induced inflammatory mechanisms, particularly during the acute phase. Following NE, injured cells release damage-associated molecular patterns (DAMPs) that stimulate pattern recognition receptors, leading to the activation of resident macrophages, expression of proinflammatory cytokines and chemokines, and infiltration of circulating immune cells.^7–10,13^ These early immune responses peak within 7 days following noise injury and subsequently subside, followed by a phase of immune resolution that is often incomplete, resulting in persistent inflammation characterized by elevated macrophage levels.^6,9,11,54,57^ In this study, we observed robust C3 activation as early as 1DPNE (Fig. 2), indicating that the complement system is among the first pathways activated by noise injury. C3 deficiency reduced, but did not eliminate NE-induced macrophage activation at 5DPNE (Fig. 6E-H), suggesting that complement activation is not the dominant determinant of the acute response, potentially because direct cellular injury, oxidative stress, and parallel inflammatory pathways remain intact.^2,7,58^ Noise-induced inflammation can be activated through the TLR4, NLRP3 inflammasome and cytokine pathways such as IL-6 signaling; whereas pharmacological inhibition of these pathways attenuates cochlear inflammation and auditory injury after NE.^14–17^ These parallel mechanisms may compensate for the absence of C3 and contribute to the similarly early injury observed in WT and C3KO mice. In contrast, the protection observed in C3KO mice from 14DPNE to 60DPNE suggests a major role for sustained C3 signaling in maintaining or amplifying inflammation-driven progressive pathology. Complement anaphylatoxin signaling, including C3a–C3aR signaling, may also synergize with TLR pathways to enhance MAPK/NF-κB activation and proinflammatory cytokine production, whereas C3a and downstream complement effectors can promote NLRP3-dependent IL-1β release.^59–62^ Overall, the roles of complement activation in NIHL pathogenesis (Fig. 7) are consistent with those in other disease models, in which complement primes microglia and promotes synapse loss or neuronal injury, whereas C3 deficiency or complement inhibition reduces chronic neuroinflammation and degeneration.^33,34,36–38,63^

Persistent cellular debris in the cochlea following noise injury is likely the stimulus sustaining prolonged complement activation. C3 deposition and Myo7a-positive remnants were observed long after NE, despite stabilization of OHC loss (Fig. 2), suggesting that cellular debris remains incompletely cleared, consistent with previous reports.^1,64^ It may result from the unique immune environment of the organ of Corti, which normally lacks resident professional phagocytes.^8,18–20^ Following NE, cochlear macrophages can potentially migrate toward the IHC synaptic region and directly contact damaged synapses,^13^ but whether they directly access OHC lesions or extend processes into the OHC sensory epithelium remains unresolved. Supporting cells, including Deiters’ cells, can engulf damaged hair cells and debris, but their clearance capacity may be limited.^1,19,21,22^

Orphaned MOC boutons emerged as the predominant C3-associated structures at 14DPNE and exhibited two distinct VAChT-labeling phenotypes: compact, shrunken boutons and enlarged, diffuse boutons with reduced VAChT intensity. Comparable efferent abnormalities have been described after acoustic injury and during aging.^4,47,48,53^ The two phenotypes could represent distinct pathways of bouton degeneration or distinct responses to local injury. OHCs can die through apoptosis, necrosis, necroptosis, and other pathways after acoustic trauma, potentially generating different molecular environments for their associated terminals,^65,66^ which likely impact the degeneration of MOC terminals. After severe NE at 112 dB SPL, C3 deficiency preserved MOC bouton area but did not improve ABR thresholds, wave I amplitudes, or OHC survival. The lack of functional rescue may reflect the profound injury and restricted dynamic range produced by this exposure. It is also consistent with the primarily modulatory role of the MOC system: MOC signaling influences cochlear gain, sound processing in noise, and vulnerability to acoustic injury without directly determining absolute hearing thresholds.^5,67,68^ Notably, MOC bouton loss occurred in apical and middle turns without detectable OHC loss, consistent with previous evidence that efferent contacts can be disrupted in the absence of overt hair-cell death.^53^ Thus, C3-sensitive MOC degeneration can occur independently of loss of the postsynaptic OHC. Direct measurements of MOC function will be able to determine whether better structural preservation of MOC boutons in C3KO mice improves efferent function.

In summary, our results demonstrate that the complement system plays a critical role in noise-induced cochlear pathology by recognizing tissue damage, promoting immune activation, and importantly, sustaining chronic inflammation, thereby exacerbating progressive cochlear damage and hearing decline. Targeting complement signaling may provide a potential therapeutic strategy to mitigate noise-induced cochlear damage and alleviate NIHL.

## Methods

### Animals

All experiments were conducted under the guidelines of the protocols approved by the Institutional Animal Care and Use Committee of The Ohio State University (IACUC protocol number: 2018A00000055-R2). CBA/CaJ mice (JAX: 000654), C57BL/6J mice (JAX: 000664), and homozygous C3KO mice (C3−/−; JAX: 029661) were purchased from The Jackson Laboratory (Bar Harbor, ME, USA), bred, and maintained at the animal facility at The Ohio State University (Columbus, OH, USA) under a 12:12-h light/dark cycle with ad libitum access to food and water. Ambient noise level was measured inside the facility and was less than 70 dB SPL in broadband, and below 30 dB SPL at 10 kHz. All mice were used by 17 weeks of age, before the onset of early age-related hearing loss in strains carrying the Cdh23*^ahl^* allele.^69,70^ Both male and female mice were used in all experiments. No obvious sex differences were observed; however, the data set lacked sufficient statistical power to support a detailed sex-based analysis.

### Generation of Calb2-iDTR Mice

Homozygous Calb2-Cre mice (B6(Cg)-Calb2*^tm1(cre)Zjh^*/J; JAX: 010774) and homozygous ROSA26iDTR knock-in mice (C57BL/6-*Gt(ROSA)26Sor^tm1(HBEGF)Awai^*/J; JAX: 007900) were purchased from The Jackson Laboratory (Bar Harbor, ME, USA), and were crossed to create Calb2-iDTR mice that express diphtheria toxin (DT) receptors in calb2-expressing IHCs and SGNs, which are susceptible to ablation following DT injection. Mice at 11-17 weeks of age received two intraperitoneal DT injections at the dose of 20ng/g on two consecutive days, and their cochleae were harvested one day after the second injection to examine complement C3 deposition on degenerating cochlear synapses from affected SGNs.

### Auditory brainstem response (ABR)

Auditory brainstem responses (ABRs) to clicks and tone bursts of various frequencies were recorded to assess hearing status in mice, following protocols previously described (Wang et al., 2019). Briefly, mice were deeply anesthetized using ketamine (100 mg/kg) and xylazine (10 mg/kg) via IP injection, and positioned within a sound-attenuating chamber. Core body temperature was maintained at approximately 36 °C using a feedback-controlled heating pad. ABRs to sound stimuli were recorded using the RZ6-A-P1 system and BioSigRZ software (Tucker-Davis Technologies). Monophasic clicks (0.1 ms duration, 21 presentations per second, alternating phase) were delivered via a free-field MF1 magnetic speaker placed 10 cm from the ipsilateral ear. Needle electrodes were inserted at the ipsilateral pinna and vertex, with the ground electrode placed at the rump. For each sound level, responses were averaged over 512 repetitions.

### Noise exposure

Mice at the age of 6-10 weeks were placed in a wire mesh cage suspended in a reverberant exposure box, awake and unrestrained, and exposed to an octave band (8 – 16 kHz) noise for two hours at the level of 112 or 106 dB SPL. Mice were euthanized at different time points ranging from one hour to 60 days post exposure to examine cochlea damage across time.

### Tissue isolation and whole mount cochlea preparation

Under deep anesthesia following ABR measurement, mice were decapitated, and the skulls were opened to retrieve the temporal bones for subsequent processing. Each cochlea was carefully dissected out of the temporal bone and flushed with 4% paraformaldehyde (PFA) in 0.1 M phosphate buffered saline (PBS). Cochleae were fixed overnight in ice-cold 4% PFA in 0.1 M PBS and then decalcified using 0.12 M EDTA in 0.1 M PBS for 48 hours. Apex, middle and base turns of the cochlea were dissected out of the labyrinth under a dissection microscope in 0.1 M PBS, followed by immunohistochemistry as detailed below.

### Immunohistochemistry

After tissue preparation, whole-mount cochlear tissue was stained as free-floating sections in a 12-well plate. Tissue sections were blocked using 2% BSA, 0.1% Triton X-100 in 0.1 M PBS for 1 h at room temperature. Following blocking, primary antibodies were applied overnight at 4°C in 1% BSA, 0.1% Triton X-100 in 0.1 M PBS. Primary antibodies used were: mouse anti-CtBP2 (#612044, BD Biosciences, dilution 1:500), rat anti-C3 complement (#ab11862, Abcam, dilution 1:500), rat anti-CD68, (#MCA1957; Bio-Rad, dilution 1:200), rabbit anti-Myo7a (#25-6790, Proteus Biosciences, dilution 1:500), guinea pig anti-VAChT (#139105, Synaptic Systems, dilution 1:500), guinea pig anti-Homer1 (#160005, Synaptic Systems, dilution 1:500), guinea-pig anti-Iba1, (# 234004; Synaptic Systems, dilution 1:500). Sections were then rinsed three times with 0.1 M PBS for 15 min at room temperature, then secondary antibodies: donkey anti-mouse IgG, Alexa Fluor 488 (#A21202, Thermo Fisher Scientific, dilution 1:250), donkey anti-rat IgG, Alexa Fluor 488 (#A21208, Thermo Fisher Scientific, dilution 1:250), goat anti-rat IgG, Alexa Fluor 594 (#A11007, Thermo Fisher Scientific, dilution 1:250), goat anti-rabbit IgG, Alexa Fluor 594 (#A11037, Thermo Fisher Scientific, dilution 1:250), goat anti-guinea pig IgG, Alexa Fluor 647 (#A21450, Thermo Fisher Scientific, dilution 1:250), goat anti-rabbit IgG, Alexa Fluor 750 (#A21039, Thermo Fisher Scientific, dilution 1:250), were applied overnight at 4°C in 1% BSA, 0.1% Triton X-100 in 0.1 M PBS. Finally, DAPI Fluoromount-G mounting medium (Southern Biotech) was used to mount the slices and highlight the cell nucleus.

### Imaging

All tissues were imaged using an FV3000 confocal microscope (Olympus, Tokyo, Japan). Wide-view images were collected using a 10× air objective, a z-step of 2 µm, and a resolution of 1,024 × 1,024. High-magnification images were collected using a 20× air or 60× oil immersion objective with 1.0-2.0 digital zoom, a z-step of 0.7 or 0.3 µm and resolution of 800 × 800.

### Image analysis

Image processing and quantitative analyses were performed using ImageJ (National Institutes of Health, Bethesda, MD, USA) and Imaris (version 9.5.0; Oxford Instruments). Confocal z-stacks were converted to two-dimensional maximum-intensity projections in ImageJ, and individual fluorescence channels were analyzed as appropriate.

### C3 fluorescence intensity

Two to three high-magnification (60×) confocal images were acquired from the apical, middle, and basal turns of each cochlear whole mount. For each image, the mean fluorescence intensity of C3 within a 150-µm region of interest (ROI) was quantified in ImageJ following supervised automated thresholding.

### Type-1 and type-2 MOC efferent boutons analysis

Two to three high-magnification (60×) confocal images were acquired from the apical, middle, and basal turns of each cochlear whole mount. For each image, C3-labeled VAChT-positive orphaned MOC efferent boutons within a 150-µm ROI was analyzed. Based on their VAChT-labeling patterns, C3-labeled boutons were classified into two phenotypes: type 1 boutons appeared compact and shrunken, whereas type 2 boutons appeared enlarged, diffuse, and fragmented. Mean VAChT fluorescence intensity and area of each classified MOC boutons were measured in ImageJ following supervised automated thresholding.

### Total area of MOC efferent boutons

Using the 60× images described above, the total area occupied by VAChT-labeled medial olivocochlear (MOC) efferent boutons within each 150-µm ROI was measured in ImageJ following supervised automated thresholding. Signals arising from occasional nonspecific VAChT staining were manually excluded before quantification.

### Hair cells and synaptic ribbons

Two to three 60× confocal images were acquired from each cochlear turn. Myo7a-labeled outer and inner hair cells were counted within a 100-µm ROI in each image. CtBP2-labeled synaptic ribbon puncta were quantified in three to five discrete inner hair cells per image.

### Cochlear macrophages

Two to three 20× confocal images were acquired from the apical, middle, and basal turns of each cochlear whole mount. Iba1-labeled macrophages were quantified separately in the basilar membrane (BM) and osseous spiral lamina (OSL). The BM was manually outlined in each image, and all macrophages within the outlined region were counted. BM macrophage counts were normalized to a 150 × 150 µm sampling area.

For the OSL, three nonoverlapping 150 × 150 µm² ROIs were selected while the investigator was blinded to the Iba1 channel and viewing only the DAPI channel. Iba1-labeled macrophages were then counted within each ROI. Because macrophage processes frequently overlapped or intertwined, individual slices throughout each z-stack were carefully reviewed to distinguish individual cells.

### CD68 fluorescence intensity

Using the 20× images described above, within the BM and OSL, Iba1-labeled macrophages were identified in ImageJ using supervised automated thresholding and used to define macrophage ROIs. After supervised automated thresholding of the CD68 channel, mean CD68 fluorescence intensity was quantified within these Iba1-defined ROIs.

### Three-dimensional reconstruction of confocal images

Three-dimensional reconstructions of confocal z-stacks were generated using Imaris. C3 immunoreactivity (green), Myo7a-labeled sensory hair cells (red), and VAChT-labeled medial olivocochlear (MOC) efferent boutons (magenta) contacting the basal pole of outer hair cells were reconstructed separately using semiautomated masking and surface-rendering tools. Regions outside the area of interest were excluded during segmentation. For visualization, DAPI-labeled basal nuclear region of outer hair cells was excluded from surface rendering to reduce overlap with adjacent MOC boutons. C3 opsonization of cellular structures was assessed based on its three-dimensional colocalization with the corresponding cellular markers.

### Statistics

Statistical analyses were performed using GraphPad Prism 10 software. One-way ANOVA and post hoc Tukey’s multiple comparisons test were used to compare means of more than two groups. Two-way ANOVA was used to make comparisons across more than two groups followed by Šídák’s or Tukey’s multiple comparisons test. All statistic tests were two-tailed unpaired, and *P*-values are denoted as: ns (not significant) = *P* > 0.05, \**P* < 0.05, \*\**P* < 0.01, \*\*\**P* < 0.001, and \*\*\*\**P* < 0.0001. All data were reported as the mean ± SEM.

## Author contributions

ZG, BS, and RX designed the research. ZG and SL performed experiments. ZG, MS, AW, CB, and KG analyzed the data. ZG and RX drafted the paper. All authors edited and approved the final version of the paper submitted for publication. All authors qualify for authorship and agree to be accountable for the work.

## Acknowledgement

All confocal images were acquired using microscopes at the Campus Microscopy and Imaging Facility (CMIF) at The Ohio State University.

## References

1. Abrashkin, K. A. et al. The fate of outer hair cells after acoustic or ototoxic insults. Hear. Res. 218, 20–29 (2006).

2. Wang, Y., Hirose, K. & Liberman, M. C. Dynamics of noise-induced cellular injury and repair in the mouse cochlea. J. Assoc. Res. Otolaryngol. 3, 248–268 (2002).

3. Kujawa, S. G. & Liberman, M. C. Adding insult to injury: cochlear nerve degeneration after “temporary” noise-induced hearing loss. J. Neurosci. 29, 14077–14085 (2009).

4. Canlon, B., Fransson, A. & Viberg, A. Medial olivocochlear efferent terminals are protected by sound conditioning. Brain Res. 850, 253–260 (1999).

5. Fuchs, P. A. & Lauer, A. M. Efferent inhibition of the cochlea. Cold Spring Harb. Perspect. Med. 9, a033530 (2019).

6. Fernandez, K. A., Jeffers, P. W. C., Lall, K., Liberman, M. C. & Kujawa, S. G. Aging after noise exposure: acceleration of cochlear synaptopathy in “recovered” ears. J. Neurosci. 35, 7509–7520 (2015).

7. Fujioka, M. et al. Proinflammatory cytokines expression in noise-induced damaged cochlea. J. Neurosci. Res. 83, 575–583 (2006).

8. Yang, W., Vethanayagam, R. R., Dong, Y., Cai, Q. & Hu, B. H. Activation of the antigen presentation function of mononuclear phagocyte populations associated with the basilar membrane of the cochlea after acoustic overstimulation. Neuroscience 303, 1–15 (2015).

9. Wood, M. B. & Zuo, J. The contribution of immune infiltrates to ototoxicity and cochlear hair cell loss. Front. Cell. Neurosci. 11, 106 (2017).

10. Rai, V. et al. The immune response after noise damage in the cochlea is characterized by a heterogeneous mix of adaptive and innate immune cells. Sci. Rep. 10, 15167 (2020).

11. Kaur, T. et al. Fractalkine signaling regulates macrophage recruitment into the cochlea and promotes the survival of spiral ganglion neurons after selective hair cell lesion. J. Neurosci. 35, 15050–15061 (2015).

12. Kaur, T., Ohlemiller, K. K. & Warchol, M. E. Genetic disruption of fractalkine signaling leads to enhanced loss of cochlear afferents following ototoxic or acoustic injury. J. Comp. Neurol. 526, 824–835 (2018).

13. Manickam, V. et al. Macrophages promote repair of inner hair cell ribbon synapses following noise-induced cochlear synaptopathy. J. Neurosci. 43, 2075–2089 (2023).

14. Pan, J. et al. Activated tissue-resident macrophages contribute to hair cell insults in noise-induced hearing loss in mice. Commun. Biol. 7, 1078 (2024).

15. Wakabayashi, K. et al. Blockade of interleukin-6 signaling suppressed cochlear inflammatory response and improved hearing impairment in noise-damaged mice cochlea. Neurosci. Res. 66, 345–352 (2010).

16. Li, M. et al. Oridonin ameliorates noise-induced hearing loss by blocking NLRP3 - NEK7 mediated inflammasome activation. Int. Immunopharmacol. 95, 107576 (2021).

17. Vethanayagam, R. R., Yang, W., Dong, Y. & Hu, B. H. Toll-like receptor 4 modulates the cochlear immune response to acoustic injury. Cell Death Dis. 7, e2245 (2016).

18. Hirose, K., Discolo, C. M., Keasler, J. R. & Ransohoff, R. Mononuclear phagocytes migrate into the murine cochlea after acoustic trauma. J. Comp. Neurol. 489, 180–194 (2005).

19. Hirose, K., Rutherford, M. A. & Warchol, M. E. Two cell populations participate in clearance of damaged hair cells from the sensory epithelia of the inner ear. Hear. Res. 352, 70–81 (2017).

20. Okano, T. et al. Bone marrow-derived cells expressing Iba1 are constitutively present as resident tissue macrophages in the mouse cochlea. J. Neurosci. Res. 86, 1758–1767 (2008).

21. Anttonen, T. et al. How to bury the dead: elimination of apoptotic hair cells from the hearing organ of the mouse. J. Assoc. Res. Otolaryngol. 15, 975–992 (2014).

22. Monzack, E. L., May, L. A., Roy, S., Gale, J. E. & Cunningham, L. L. Live imaging the phagocytic activity of inner ear supporting cells in response to hair cell death. Cell Death Differ. 22, 1995–2005 (2015).

23. Tabas, I. & Glass, C. K. Anti-inflammatory therapy in chronic disease: challenges and opportunities. Science 339, 166–172 (2013).

24. Medzhitov, R. Origin and physiological roles of inflammation. Nature 454, 428–435 (2008).

25. Fishelson, Z., Attali, G. & Mevorach, D. Complement and apoptosis. Mol. Immunol. 38, 207–219 (2001).

26. Dunkelberger, J. R. & Song, W.-C. Complement and its role in innate and adaptive immune responses. Cell Res. 20, 34–50 (2010).

27. Ricklin, D., Reis, E. S., Mastellos, D. C., Gros, P. & Lambris, J. D. Complement component C3—the “Swiss Army Knife” of innate immunity and host defense. Immunol. Rev. 274, 33–58 (2016).

28. Janssen, B. J. C., Christodoulidou, A., McCarthy, A., Lambris, J. D. & Gros, P. Structure of C3b reveals conformational changes that underlie complement activity. Nature 444, 213–216 (2006).

29. Papanastasiou, M. et al. Structural implications for the formation and function of the complement effector protein iC3b. J. Immunol. 198, 3326–3335 (2017).

30. Vandendriessche, S., Cambier, S., Proost, P. & Marques, P. E. Complement receptors and their role in leukocyte recruitment and phagocytosis. Front. Cell Dev. Biol. 9, 624025 (2021).

31. Stevens, B. et al. The classical complement cascade mediates CNS synapse elimination. Cell 131, 1164–1178 (2007).

32. Schafer, D. P. et al. Microglia sculpt postnatal neural circuits in an activity and complement-dependent manner. Neuron 74, 691–705 (2012).

33. Ramaglia, V., et al. C3-dependent mechanism of microglial priming relevant to multiple sclerosis. Proc. Natl Acad. Sci. USA 109, 965-970 (2012).

34. Hong, S. et al. Complement and microglia mediate early synapse loss in Alzheimer mouse models. Science 352, 712–716 (2016).

35. Litvinchuk, A. et al. Complement C3aR inactivation attenuates tau pathology and reverses an immune network deregulated in tauopathy models and Alzheimer’s disease. Neuron 100, 1337–1353.e5 (2018).

36. Shi, Q. et al. Complement C3-deficient mice fail to display age-related hippocampal decline. J. Neurosci. 35, 13029–13042 (2015).

37. Shi, Q. et al. Complement C3 deficiency protects against neurodegeneration in aged plaque-rich APP/PS1 mice. Sci. Transl. Med. 9, eaaf6295 (2017).

38. Alawieh, A., Langley, E. F., Weber, S., Adkins, D. & Tomlinson, S. Identifying the role of complement in triggering neuroinflammation after traumatic brain injury. J. Neurosci. 38, 2519–2532 (2018).

39. Seicol, B. J., Lin, S. & Xie, R. Age-related hearing loss is accompanied by chronic inflammation in the cochlea and the cochlear nucleus. Front. Aging Neurosci. 14, 846804 (2022).

40. Brown, L. N. et al. Complement factor B is essential for the proper function of the peripheral auditory system. Front. Neurol. 14, 1214408 (2023).

41. Patel, M. et al. Transcriptome characterization by RNA-seq reveals the involvement of the complement components in noise-traumatized rat cochleae. Neuroscience 248, 1–16 (2013).

42. Cai, Q. et al. Molecular profile of cochlear immunity in the resident cells of the organ of Corti. J. Neuroinflammation 11, 173 (2014).

43. Qi, Y. et al. Deletion of C1ql1 causes hearing loss and abnormal auditory nerve fibers in the mouse cochlea. Front. Cell. Neurosci. 15, 713651 (2021).

44. Fernandez, K. A. et al. Noise-induced Cochlear Synaptopathy with and Without Sensory Cell Loss. Neuroscience 427, 43–57 (2020).

45. Loeffler, D. A., Camp, D. M. & Bennett, D. A. Plaque complement activation and cognitive loss in Alzheimer’s disease. J. Neuroinflammation 5, 9 (2008).

46. Williams, J. A. E. et al. Regulation of C3 activation by the alternative complement pathway in the mouse retina. PLoS ONE 11, e0161898 (2016).

47. Dörje, N. M. et al. Age-related alterations in efferent medial olivocochlear-outer hair cell and primary auditory ribbon synapses in CBA/J mice. Front. Cell. Neurosci. 18, 1412450 (2024).

48. Fu, B. et al. Age-related synaptic loss of the medial olivocochlear efferent innervation. Mol. Neurodegener. 5, 53 (2010).

49. Yu, L. et al. A protective mechanism against antibiotic-induced ototoxicity: role of prestin. PLoS ONE 6, e17322 (2011).

50. Liberman, L. D. & Liberman, M. C. Dynamics of cochlear synaptopathy after acoustic overexposure. J. Assoc. Res. Otolaryngol. 16, 205–219 (2015).

51. Devaux, P., Christiansen, D., Fontaine, M. & Gerlier, D. Control of C3b and C5b deposition by CD46 (membrane cofactor protein) after alternative but not classical complement activation. Eur. J. Immunol. 29, 815–822 (1999).

52. Shrestha, B. R. et al. Sensory neuron diversity in the inner ear is shaped by activity. Cell 174, 1229–1246.e17 (2018).

53. Boero, L. E. et al. Enhancement of the medial olivocochlear system prevents hidden hearing loss. J. Neurosci. 38, 7440–7451 (2018).

54. Frye, M. D., Zhang, C. & Hu, B. H. Lower level noise exposure that produces only TTS modulates the immune homeostasis of cochlear macrophages. J. Neuroimmunol. 323, 152–166 (2018).

55. Zhang, C. et al. New insights on repeated acoustic injury: augmentation of cochlear susceptibility and inflammatory reaction resultant of prior acoustic injury. Hear. Res. 393, 107996 (2020).

56. Song, L., Lee, C. & Schindler, C. Deletion of the murine scavenger receptor CD68. J. Lipid Res. 52, 1542–1550 (2011).

57. Tan, W. J. T., Thorne, P. R. & Vlajkovic, S. M. Characterisation of cochlear inflammation in mice following acute and chronic noise exposure. Histochem. Cell Biol. 146, 219–230 (2016).

58. Honkura, Y. et al. NRF2 is a key target for prevention of noise-induced hearing loss by reducing oxidative damage of cochlea. Sci. Rep. 6, 19329 (2016).

59. Zhang, X. et al. Regulation of Toll-like receptor–mediated inflammatory response by complement in vivo. Blood 110, 228–236 (2007).

60. Fang, C., Zhang, X., Miwa, T. & Song, W.-C. Complement promotes the development of inflammatory T-helper 17 cells through synergistic interaction with Toll-like receptor signaling and interleukin-6 production. Blood 114, 1005–1015 (2009).

61. Asgari, E. et al. C3a modulates IL-1β secretion in human monocytes by regulating ATP efflux and subsequent NLRP3 inflammasome activation. Blood 122, 3473–3481 (2013).

62. Laudisi, F. et al. Cutting edge: the NLRP3 inflammasome links complement-mediated inflammation and IL-1β release. J. Immunol. 191, 1006–1010 (2013).

63. Kalinec, G. M., Lomberk, G., Urrutia, R. A. & Kalinec, F. Resolution of cochlear inflammation: novel target for preventing or ameliorating drug-, noise- and age-related hearing loss. Front. Cell. Neurosci. 11, 192 (2017).

64. Lee, S. et al. Scar Formation and Debris Elimination during Hair Cell Degeneration in the Adult DTR Mouse. Neuroscience 453, 57–68 (2021).

65. Bohne, B. A., Harding, G. W. & Lee, S. C. Death pathways in noise-damaged outer hair cells. Hear. Res. 223, 61–70 (2007).

66. Zheng, H.-W., Chen, J. & Sha, S.-H. Receptor-interacting protein kinases modulate noise-induced sensory hair cell death. Cell Death Dis. 5, e1262 (2014).

67. Guinan, J. J. Olivocochlear efferents: their action, effects, measurement and uses, and the impact of the new conception of cochlear mechanical responses. Hear. Res. 362, 38–47 (2017).

68. Mondul, J. A., Burke, K., Morley, B. & Lauer, A. M. Alpha9alpha10 knockout mice show altered physiological and behavioral responses to signals in masking noise. J. Acoust. Soc. Am. 155, 3183–3194 (2024).

69. Ison, J. R., Allen, P. D. & O’Neill, W. E. Age-related hearing loss in C57BL/6J mice has both frequency-specific and non-frequency-specific components that produce a hyperacusis-like exaggeration of the acoustic startle reflex. J. Assoc. Res. Otolaryngol. 8, 539–550 (2007).

70. Mock, B. E., Vijayakumar, S., Pierce, J., Jones, T. A. & Jones, S. M. Differential effects of Cdh23^753A^ on auditory and vestibular functional aging in C57BL/6J mice. Neurobiol. Aging 43, 13–22 (2016).

