## Supplementary Fig for "Complement-driven chronic inflammation exacerbates progressive cochlear damage and hearing decline following noise injury"

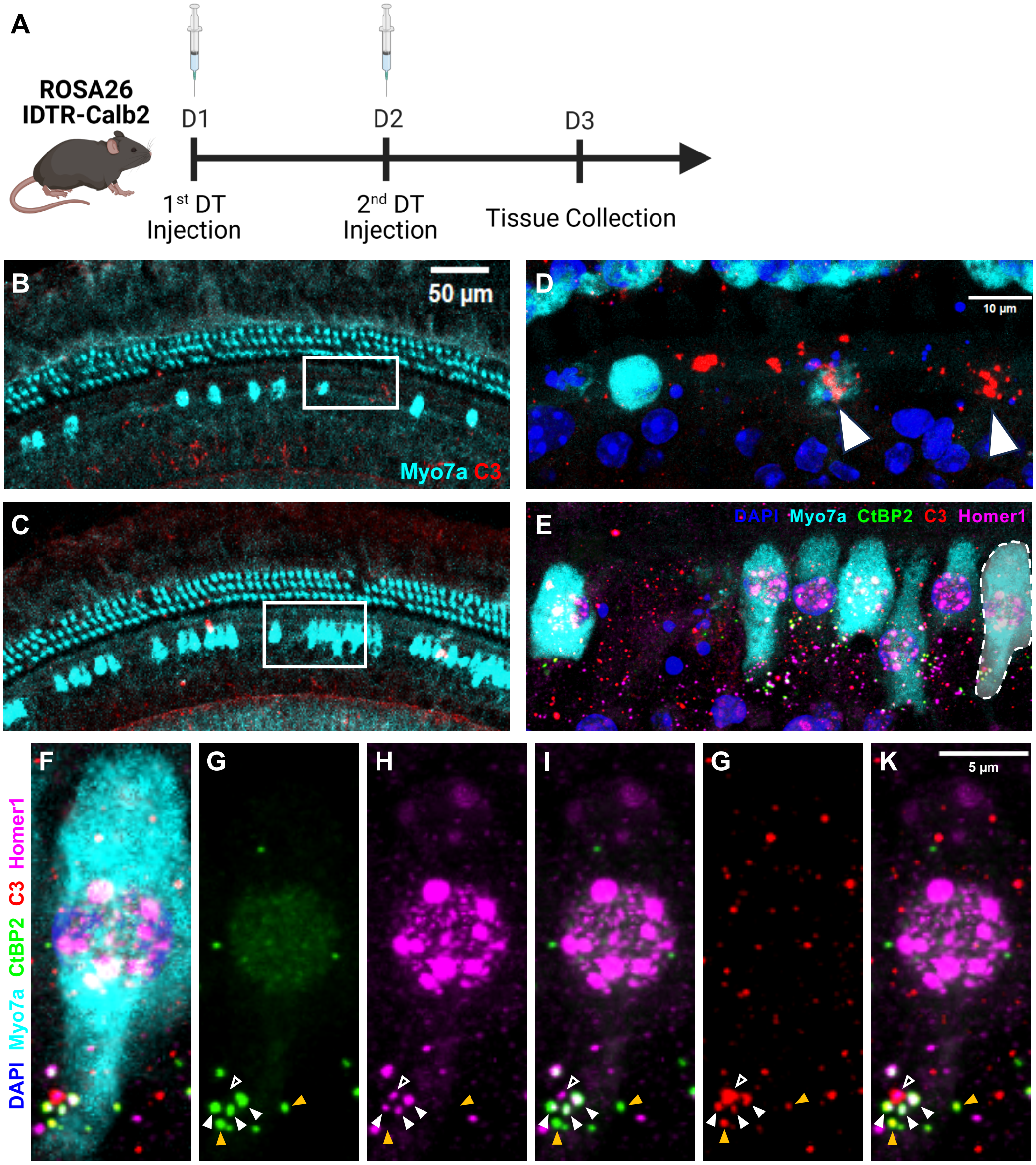


**Supplementary Fig. 1. C3 deposition localizes to damaged IHC regions and ribbon-synapse components following DT-induced injury.**

**A:** Experimental design. Calb2-iDTR mice received two intraperitoneal DT injections (20 ng/g) on consecutive days. Cochleae were collected one day after the second injection, for morphological analysis. **B-C:** Representative images of Myo7a-labeled sensory hair cells (cyan) and C3 immunoreactivity (red) in the middle turns of DT-treated cochleae. **D:** Magnified view of the boxed region in (**B**), showing C3 deposition within the damaged IHC region (white arrowheads). **E:** Magnified view of the boxed region in (**C**), showing DAPI-labeled nuclei (blue), Myo7a-labeled IHCs (cyan), C3 immunoreactivity (red), CtBP2-labeled presynaptic ribbons (green), and Homer1-labeled postsynaptic densities (magenta). **F–K:** Channel-separated and merged views of the IHC outlined in (**E**). C3 immunoreactivity colocalized with orphaned CtBP2-positive ribbons (orange arrowheads), orphaned Homer1-positive postsynaptic densities (black arrowheads), and residual CtBP2/Homer1 synaptic pairs (white arrowheads).

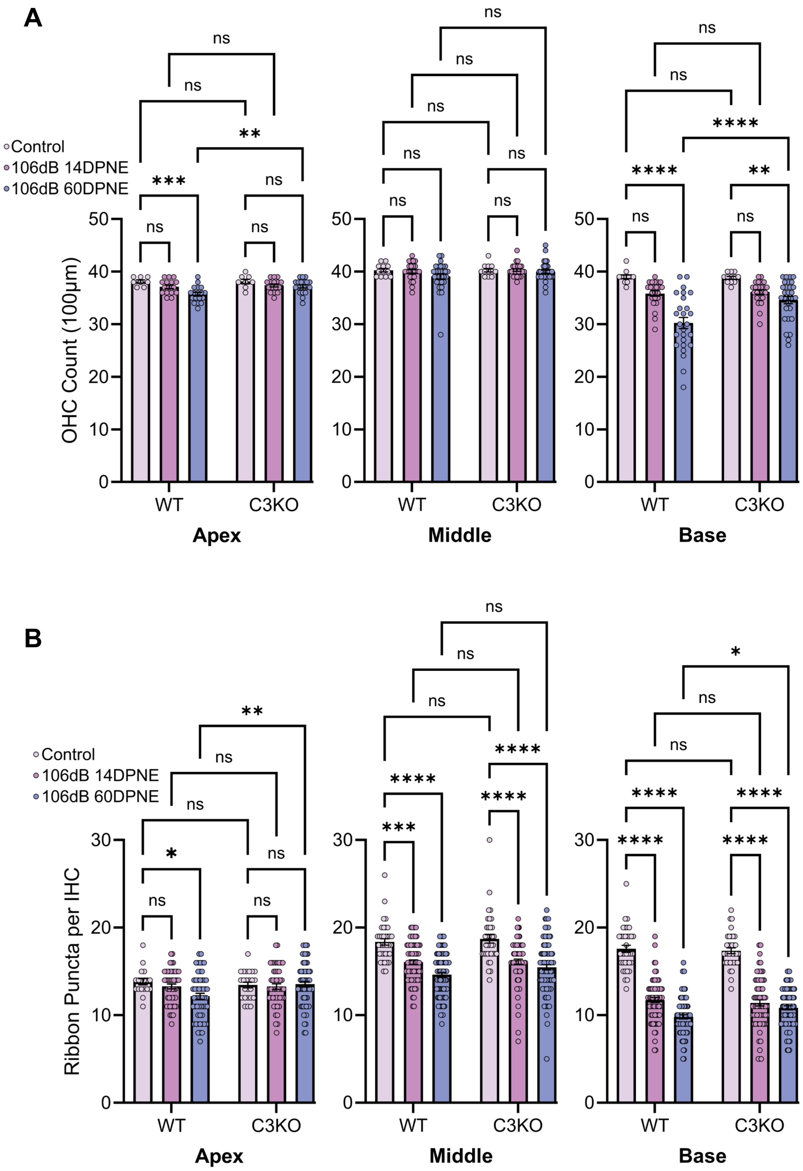


**Supplementary Fig. 2. OHC loss and ribbon-synapse degeneration at acute and chronic time points after moderate NE.**

**A:** OHC counts per 100-µm region in the apical, middle, and basal turns of control cochleae and NE WT and C3KO cochleae at 14DPNE and 60DPNE (n ≥ 8 ROIs from 4–12 mice/group). **B:** Number of CtBP2-positive ribbon puncta per IHC in the apical, middle, and basal turns of control cochleae and NE WT and C3KO cochleae at 14DPNE and 60DPNE (n ≥ 18 IHCs/group). Two-way ANOVA followed by Šídák’s multiple-comparisons test; ns, $P > 0.05$; *$P < 0.05$; **$P < 0.01$; ***$P < 0.001$; ****$P < 0.0001$.

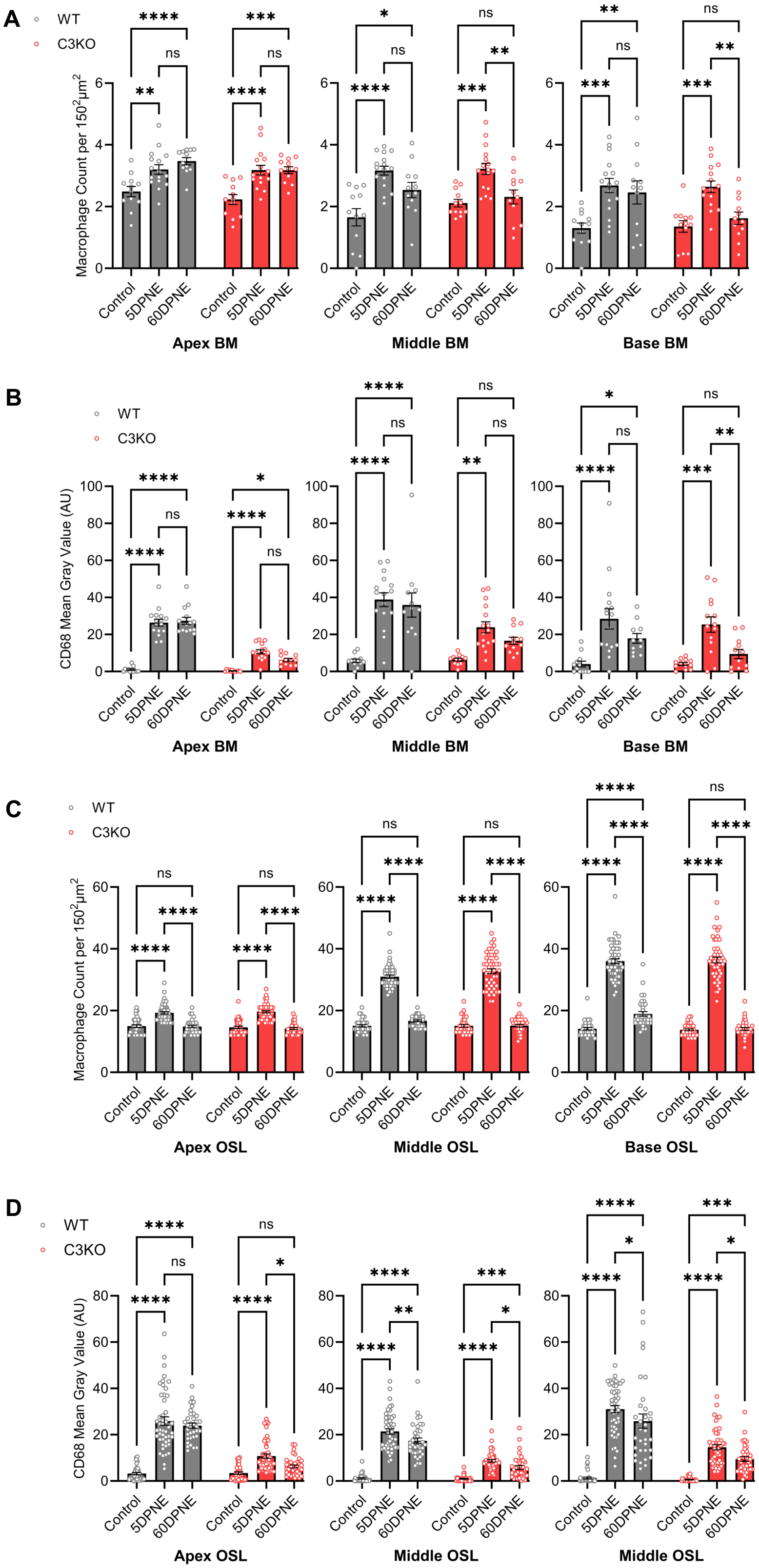


**Supplementary Fig. 3. NE induces early and persistent cochlear macrophage accumulation and activation.**

**A:** Macrophage counts in the BM of the apical, middle, and basal turns of the cochleae from WT and C3KO mice, under control and at 5DPNE and 60DPNE, normalized to a 22,500-$\mu m^2$ sampling area ($150 \times 150$ μm; $n \geq 12$ ROIs from 6–8 cochleae/group). **B:** Mean CD68 fluorescence intensity within Iba1-positive macrophages in the BM of the apical, middle, and basal turns of the cochleae from all groups ($n \geq 12$ ROIs from 6–8 cochleae/group). **C:** Macrophage counts in the OSL of the apical, middle, and basal turns, normalized to a 22,500-$\mu m^2$ sampling area ($n \geq 12$ ROIs from 6-8 cochleae/group). **D:** Mean CD68 fluorescence intensity within Iba1-positive macrophages in the OSL of the apical, middle, and basal turns ($n \geq 12$ ROIs from 6–8 cochleae/group). Two-way ANOVA followed by Šídák’s multiple-comparisons test; ns, $P > 0.05$; *$P < 0.05$; **$P < 0.01$; ***$P < 0.001$; ****$P < 0.0001$.

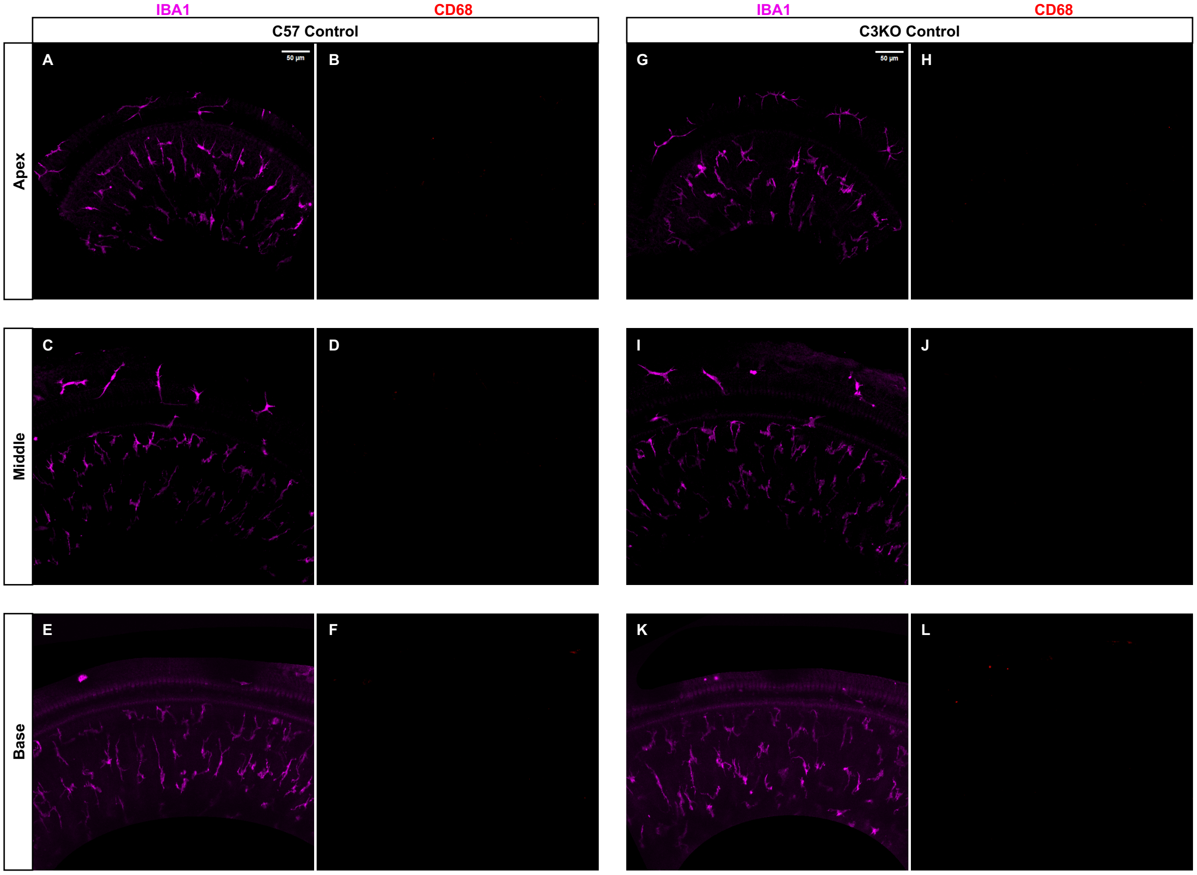


**Supplementary Fig. 4. C3 deficiency did not affect cochlear baseline macrophage homeostasis.**

**A–L:** Representative images of Iba1-labeled cochlear macrophages (magenta; left) and CD68 immunoreactivity (red; right) in the BM and OSL of apical, middle, and basal turns from control WT (**A–F**) and C3KO (**G–L**) cochleae.

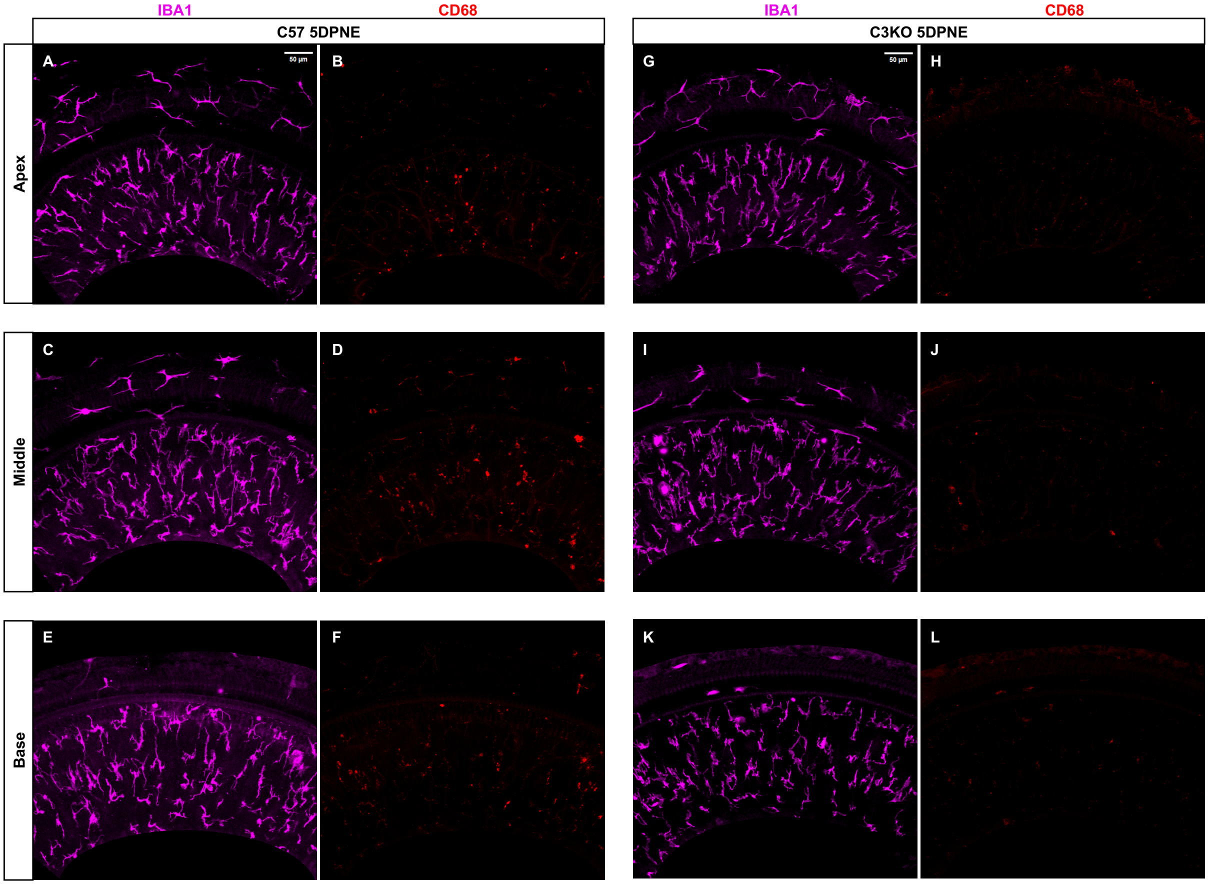


**Supplementary Fig. 5. C3 deficiency reduces acute macrophage activation in the cochlea.**
**A–L:** Representative images of Iba1-labeled cochlear macrophages (magenta; left) and CD68 immunoreactivity (red; right) in the BM and OSL of apical, middle, and basal turns of NE WT (**A–F**) and C3KO (**G–L**) cochleae at 5DPNE.

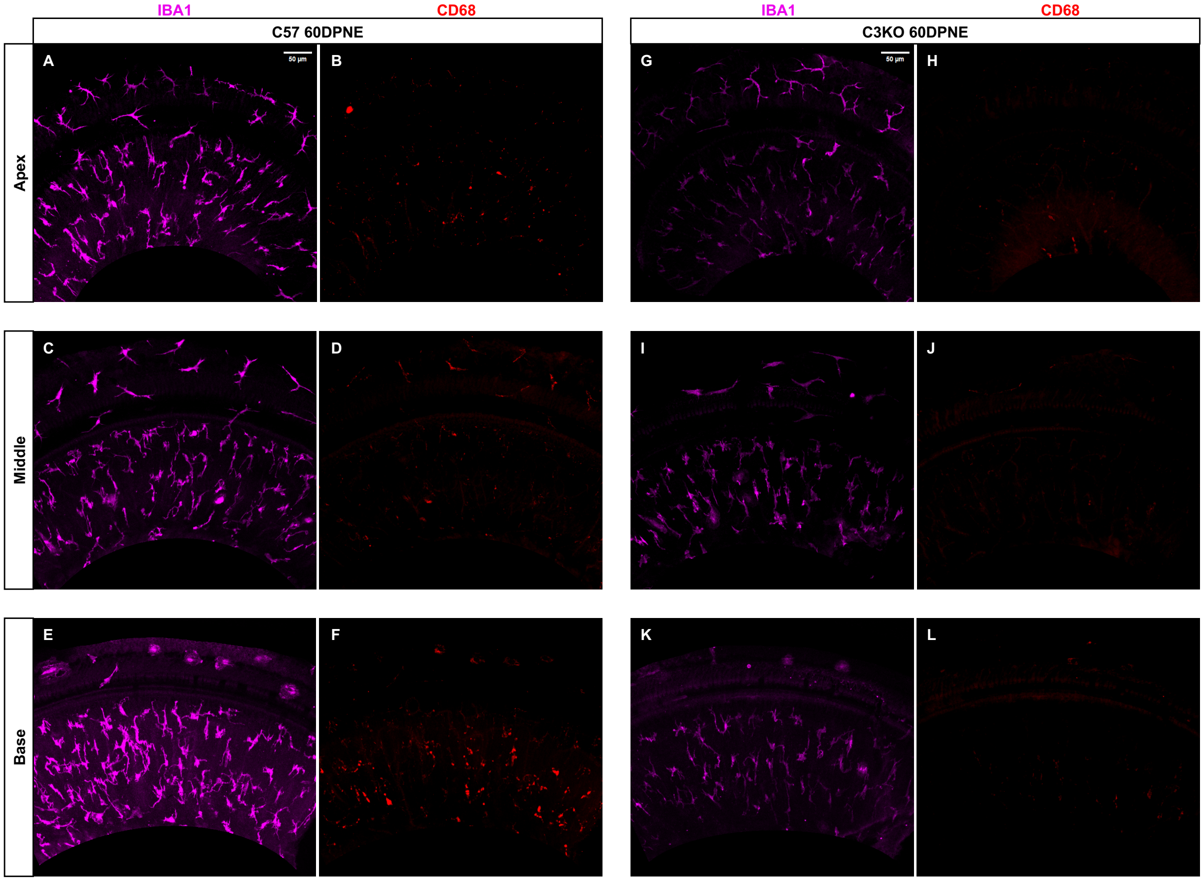


**Supplementary Fig. 6. C3 deficiency reduces chronic macrophage responses in the cochlea. A–L:** Representative images of Iba1-labeled cochlear macrophages (magenta; left) and CD68 immunoreactivity (red; right) in the BM and OSL of apical, middle, and basal turns of NE WT (**A–F**) and C3KO (**G–L**) cochleae at 60DPNE.
